# Relative JARID2 and H3K27me3 Dynamics Regulate the Naïve-to-Formative Transition

**DOI:** 10.64898/2026.12.04.771325

**Authors:** Mattia Pitasi, Andreas Lackner, Luis Miguel Cerron-Alvan, Martin Leeb

## Abstract

The Polycomb Repressive Complex 2 (PRC2) is essential for developmental transitions, yet how dynamic chromatin targeting is translated into precise transcriptional rewiring remains poorly understood. Here, using quantitative ChIP-seq and isogenic knockout mouse embryonic stem cells, we dissect the role of the PRC2.2 subcomplex during exit from naïve pluripotency. We find that JARID2 occupancy increases globally during differentiation, whereas H3K27me3 undergoes a sharp global decline, revealing an unexpected divergence between PRC2.2 targeting and catalytic output of PRC2. Despite these inverse global dynamics, JARID2 and H3K27me3 remain coordinated at a set of functionally repressed shared targets enriched for regulators of naïve and formative pluripotency. Transcriptional responses track the relative redistribution of JARID2 occupancy and H3K27me3 rather than absolute H3K27me3 levels: loci that relatively gain both features are silenced, whereas loci with relative losses are activated. Consistent with this model, low-H3K27me3 promoters in the naïve state are especially dynamic during differentiation and particularly sensitive to *Jarid2* loss. Although *Eed* and *Jarid2* deletion produce distinct transcriptional phenotypes, *Eed* loss masks the transcriptional effects of *Jarid2* loss in double-mutant cells, placing these effects in an EED-containing PRC2 context. Together, our findings identify JARID2 as a quantitative modulator of PRC2 activity that redistributes Polycomb repression across a defined set of responsive loci during naïve pluripotency exit.

## INTRODUCTION

Embryonic stem cells (ESCs) transition from a naïve to a formative state as they exit ground-state pluripotency and acquire competence for lineage specification (1-4). This process requires extensive remodelling of transcriptional and chromatin landscapes, yet how dynamic chromatin regulation is coordinated with transcriptional rewiring during cell state transitions remains incompletely understood. Prior time-resolved studies have mapped transcriptional and epigenomic progression across naïve-to-formative pluripotency, including permissive chromatin features at formative transcription-factor targets and H3K27me3-domain restriction during naïve exit (5,6)

The Polycomb repressive complex 2 (PRC2) is a central regulator of developmental gene expression through deposition of H3K27me3, a mark associated with transcriptional silencing. PRC2 exists in distinct subcomplexes, including PRC2.1 and PRC2.2, which differ in their accessory components and modes of chromatin engagement (7-9). The core PRC2 complex contains Eed, Suz12 and the catalytic core components Ezh1 and Ezh2. PRC2.1 is defined by the presence of PCL1-3, EPOP and PALI1/2, whereas PRC2.2 is defined by the presence of JARID2 and AEBP2 (7). Both share significant overlap concerning chromatin targets and show some redundancy in maintaining H3K27me3 on targets in absence of the other subcomplex. Despite overlapping chromatin targets, specific functionality has been proposed for PRC2.1 and PRC2.2. PRC2.1 has been proposed to carry the main enzymatic activity in steady state maintenance of H3K27me3 and PRC2.2 has been implicated in dynamic targeting and modulation of PRC2 activity (8,10). Despite these advances, how PRC2 subcomplexes contribute to gene regulation specifically during developmental transitions, and how their activities are coordinated in changing chromatin environments, remains poorly defined.

Previous quantitative studies have shown that naïve pluripotent cells are characterized by elevated H3K27me3 compared with more differentiated pluripotent states, both in mouse and human, indicating that Polycomb regulation is extensively remodelled during pluripotency transitions (11-14). Because JARID2 promotes PRC2 recruitment and catalytic activity (15-17), one might expect changes in JARID2 occupancy to parallel global H3K27me3 dynamics during differentiation. Whether this is the case, however, is unknown.

More fundamentally, it remains unclear whether developmental transcriptional responses are governed by global changes in Polycomb activity or by selective redistribution of PRC2 across individual target loci. Resolving this distinction is essential for understanding how widespread chromatin remodelling is translated into precise gene regulatory outcomes during early embryonic cell state transitions.

Here, we combine isogenic genetic perturbations with quantitative epigenomic and transcriptomic profiling to dissect PRC2 function during the naïve-to-formative transition. We uncover an unexpected divergence between global JARID2 and H3K27me3 dynamics and define the genetic hierarchy between PRC2 catalytic activity and its modulation by PRC2.2. Integrating chromatin and transcriptional analyses reveals that transcriptional responses are associated with relative redistribution of JARID2 and H3K27me3 rather than their absolute abundance. Together, our findings identify JARID2 as a quantitative regulator of PRC2 activity that coordinates chromatin remodelling and transcription during exit from naïve pluripotency.

## RESULTS

### Distinct roles of *Eed* and *Jarid2* during exit from naïve pluripotency

To dissect the relative contribution of core PRC2 and PRC2.2 specific factors to exit from naïve pluripotency, we performed a side-by-side analysis of isogenic *Eed* and *Jarid2* knockout mouse embryonic stem cells (ESCs). Both factors have been implicated in naïve exit, and distinct lineage outcomes following loss of *Eed*, *Jarid2* and *Mtf2* have been reported during embryoid-body differentiation (9,18-20). However, their relative roles have not been directly compared in a controlled genetic background. Here, we compare isogenic *Eed* and *Jarid2* knockouts under matched naïve and N24 conditions to examine early responses during the naïve-to-formative transition. Notably, *Jarid2* ranked higher than *Eed* in our published naïve exit screen, suggesting a stronger contribution to the naïve to formative pluripotency transition (18-20) (Fig. 1A).

**Figure 1:**
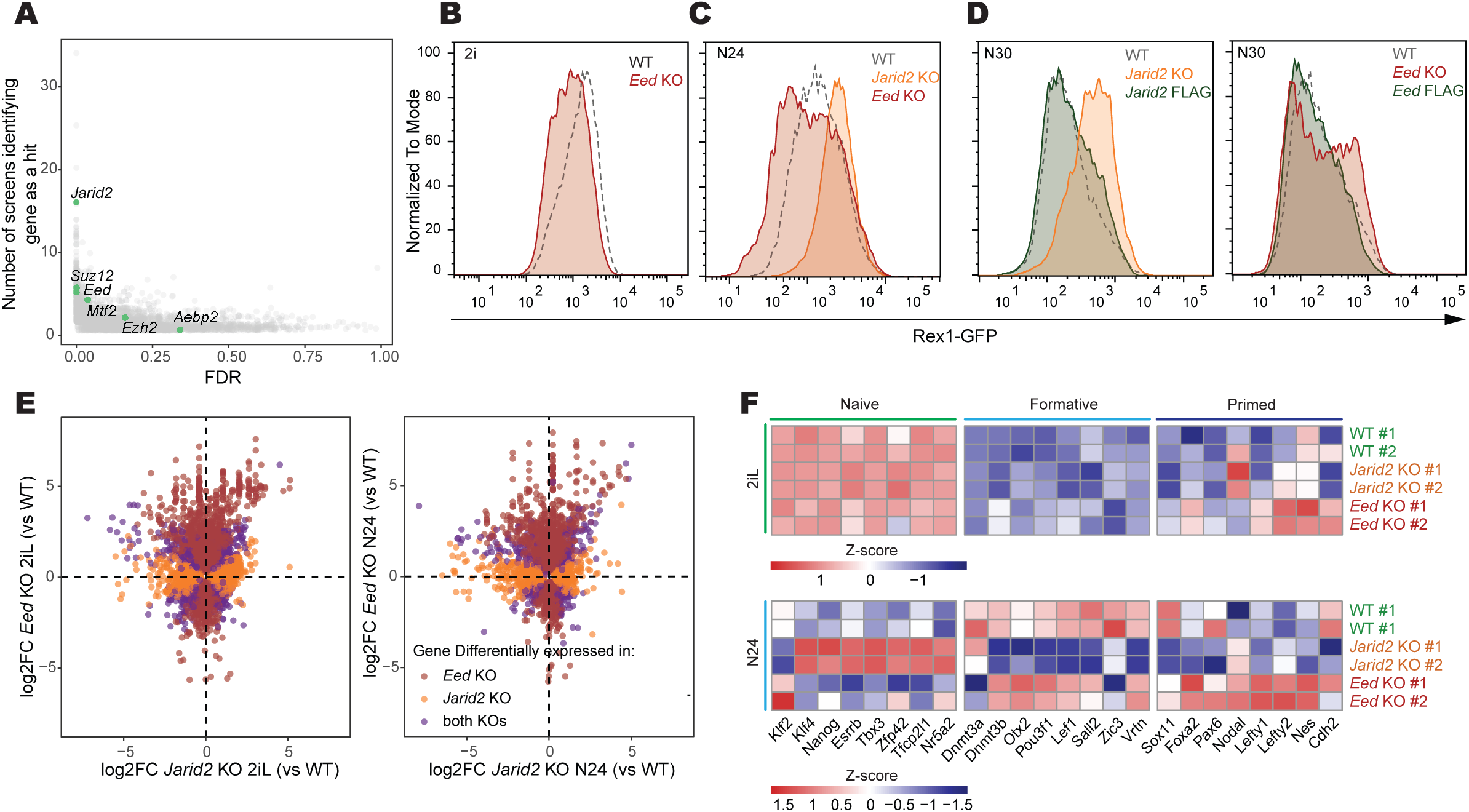
(**A**) Dot plot summarizing the genetic screens performed by (18), with some PRC2 subunits highlighted in green. (**B**) Density plot showing flow cytometry data from WT and *Eed* KO ESCs cultured in 2i medium. (**C**) Density plot showing flow cytometry data from WT, *Jarid2* KO, and *Eed* KO ESCs 24h after the onset of differentiation. (**D**) Density plots showing flow cytometry data from WT, *Jarid2* KO, and *Eed* KO ESCs and the corresponding rescue lines expressing FLAG-tagged transgenes, 30 h after the onset of differentiation. (**E**) Scatter plots comparing RNA-seq log2 fold changes between *Jarid2* KO and WT ESCs and between *Eed* KO and WT ESCs in 2iL (left) and 24 h after the onset of differentiation (right). Each dot represents a gene, colored according to differential expression in *Eed* KO, *Jarid2* KO, or both. (**F**) Heatmaps showing Z-scores of rlog-transformed, DESeq2-normalized gene expression values for naive, formative, and primed pluripotency markers in WT, *Jarid2* KO, and *Eed* KO ESCs. For 2iL-grown cells, Z-scores were calculated across samples from both 2iL and N24 conditions, although only 2iL samples are shown. For N24-grown cells, Z-scores were calculated using N24 samples only.

Under naïve culture conditions, *Eed*-deficient ESCs could be maintained in 2i/LIF (2iL) but displayed instability of the naïve state in 2i alone, as indicated by precocious downregulation of the Rex1-GFP reporter (Fig. 1B, Suppl. Fig. 1A, B). In contrast, *Jarid2* knockout ESCs showed no detectable phenotype in 2i. This shows that whereas *Eed* contributes to stable maintenance of naïve identity, *Jarid2* is dispensable for maintenance of the naïve state.

We next assessed differentiation potential after 2iL withdrawal. Despite their reduced stability in self-renewing conditions, *Eed* KO cells exhibited a delayed exit from the naïve state at N30 after an observed acceleration of *Rex1*-downregulation 24 h after 2i withdrawal induced release into differentiation (N24) (21) (Fig. 1C). In contrast, *Jarid2*-deficient ESCs showed pronounced defects upon differentiation, consistent with the reported impaired progression out of the naïve state (22). Importantly, the differentiation phenotypes were rescued by re-expression of *Eed* or *Jarid2* in the respective KO backgrounds (Fig. 1D). This side-by-side analysis in isogenic ESC lines allows for clarifying previously reported differences between *Eed*- and *Jarid2*-deficient cells by separating a role for *Eed* in both naïve-state maintenance and developmental progression from the more selective requirement for *Jarid2* during naïve exit (9,15,18,23,24).

To determine how these phenotypes are reflected at the transcriptional level, we performed RNA-seq in naïve conditions and at N24 (Suppl. Fig. 1C, D, Supplementary table 1). Both mutants showed altered transcriptional dynamics at N24. However, their molecular phenotypes differed markedly (Fig. 1E). At the level of differentially expressed genes, *Jarid2* and *Eed* mutants exhibited seemingly opposing patterns, and only a small set of genes was differentially expressed in both mutants, highlighting distinct regulatory consequences of PRC2.2 component loss. Furthermore, while *Jarid2* KO cells failed to fully repress naïve pluripotency-associated transcription factors and to upregulate components of the formative GRN, *Eed* KO cells displayed largely normal regulation of naïve and formative markers but upregulated primed post-implantation pluripotency-associated genes already in naïve culture conditions (Fig. 1F).

We then projected mutant transcriptomes onto a high-resolution wild-type time course of naïve exit (Suppl. Fig. 1E). *Jarid2* knockout cells in naïve conditions clustered with wild-type ESCs and, at N24, aligned with earlier stages along the wild-type trajectory, indicating an approximately 12h delayed but otherwise canonical differentiation path. In contrast, *Eed*-deficient cells deviated from the wild-type trajectory both in naïve conditions and after differentiation and could not be mapped onto the normal developmental progression, consistent with a loss of developmental fidelity.

Gene ontology analysis further supported the phenotypic separation between *Eed* and *Jarid2* KOs, revealing enrichment of developmental and differentiation-associated terms in *Eed*-deficient cells already under naïve culture conditions. whereas *Jarid2* loss resulted in few specific GO enrichments (Suppl. Fig. 1F, Supplementary Table 2). Jarid2 KO cells exhibited an upregulation of gene sets specific for naïve pluripotency and downregulation of formative marker gene sets at N24, tracking the differentiation defect. However, this pattern was already detectable in 2iL, indicating a consolidated naïve signature in 2iL concomitant with a reduction in basal formative gene expression in absence of *Jarid2* (Suppl. Fig. 1G, Supplementary Table 2) (18,25).

Together, these results uncover fundamentally distinct roles for PRC2 components during naïve exit. *Jarid2* is required for the timely progression of differentiation, whereas *Eed* is essential for maintaining a coherent developmental trajectory and naïve pluripotent identity, indicating that PRC2 function comprises separable contributions to the timing and fidelity of cell state transitions.

### *Jarid2* and H3K27me3 exhibit opposing global dynamics but coordinated local regulation during naïve exit

Expression time course analysis revealed distinct regulation of PRC2 components during exit from naïve pluripotency (Fig. 2A). While core PRC2 subunits such as *Eed* and *Suz12* decreased in expression over the course of differentiation, *Jarid2* levels increased sharply upon naïve exit, indicating differential regulation of PRC2 subcomplexes during this transition. Notably, analysis of independent scRNA-seq datasets from mouse ESCs (Supplementary Fig. 2A, B) and bulk RNA-seq data from human naïve ESCs (Supplementary Fig. 2C) revealed the same expression dynamics, supporting conservation of this regulatory pattern across datasets and species (26).

**Figure 2:**
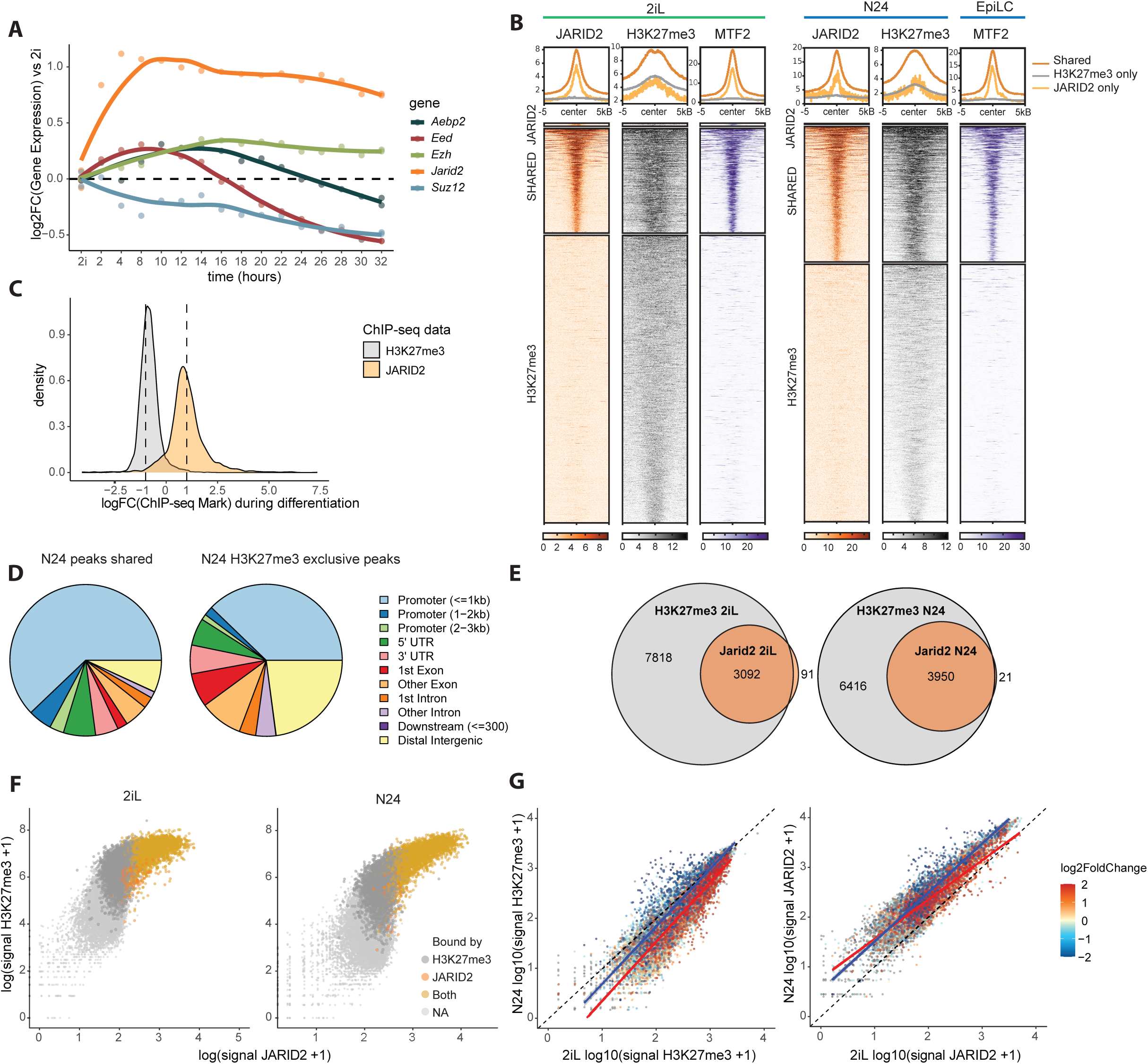
(**A**) Expression of PRC2 subunits across the RNA-seq time course from Lackner et al. (2021). (**B**) Heatmaps and density plots showing ChIP-seq signal for JARID2 and H3K27me3 in 2iL (left) and 24 h after the onset of differentiation (right), generated using deepTools. MTF2 ChIP-seq data from naive (2iL) and epiblast-like cell (EpiLC) ESCs were obtained from (8). Genes were grouped according to their occupancy by JARID2, H3K27me3, or both. (**C**) Density plots showing the logFold-change distribution of the indicated chromatin marks (JARID2 or H3K27me3) during WT cells differentiation at 24 h. (**D**) Pie charts showing the genomic features annotated by ChIPseeker for regions co-occupied by JARID2 and H3K27me3 (left) or bound by H3K27me3 only (right) 24 hours after the onset of differentiation. (**E**) Euler diagrams showing the overlap between JARID2 and H3K27me3 peaks in 2iL (left) and 24 h after the onset of differentiation (right). (**F**) Dot plots showing JARID2 and H3K27me3 signal across 30-kb genomic bins in 2iL (left) and 24 h after the onset of differentiation (right). Bins are colored according to overlap with JARID2 peaks, H3K27me3 peaks, or both. (**G**) As in (F), using annotated promoters instead of genomic bins. Each dot is colored according to the log2 fold change of its associated gene during differentiation. Regression lines were fitted separately for genes significantly upregulated and downregulated during differentiation (adjusted pvalue < 0.1).

To assess the global changes in PRC2.2 components during the transition from naïve to formative pluripotency, we first performed western blot analysis, which revealed a reduction in H3K27me3 levels accompanied by an increase in JARID2 protein levels at N24 (Supplementary Fig. 2D). To determine how these changes were reflected at the chromatin level, we performed ChIP-seq analysis for H3K27me3, JARID2 and SUZ12 (Supplementary Fig. 2E). Quantitative analysis using spike-in chromatin revealed a pronounced decrease in H3K27me3 levels between naïve conditions and N24 (Fig. 2B, C). Computational inference of normalized JARID2 level as determined by ChIP-seq, established a global increase in JARID2 chromatin occupancy accompanying the H3K27me3 reduction. In our dataset, loci co-occupied by JARID2 and H3K27me3 were more frequently promoter-associated than H3K27me3-positive loci without detected JARID2, consistent with preferential JARID2/PRC2.2 association with promoter-proximal Polycomb targets during naïve exit (Fig. 2D, Supplementary Fig. 2F) (15,16). Thus, JARID2 and H3K27me3 display opposing global dynamics during the transition from naïve to formative pluripotency, while retaining a core set of commonly bound regulatory sequences.

Despite this divergence in expression and chromatin dynamics during differentiation, virtually all JARID2-bound regions were co-occupied by H3K27me3 in 2i and at N24 (Fig. 2E). In contrast, a large fraction of H3K27me3-marked regions lacked detectable JARID2 binding, suggesting that JARID2 is required only at a subset of PRC2 target sites in pluripotent cells. However, loci co-decorated by JARID2 and H3K27me3 exhibited significantly higher H3K27me3 levels than regions with H3K27me3 alone. JARID2 occupancy positively correlated with H3K27me3 signal intensity across the genome in both naïve and formative cells (Fig. 2F, Supplementary Fig. 2G). This relationship was non-linear. Above a threshold of H3K27me3 levels, further increases in *Jarid2* binding were not accompanied by additional increases in H3K27me3 levels, indicating a potential biological or technical saturation effect. This behavior was observed in both naïve conditions and during differentiation.

Comparison with published MTF2 ChIP-seq datasets in mouse naïve and epiblast-like cells (EpiLCs, corresponding to the formative state ∼N24-N48) revealed that most JARID2-bound regions were also occupied by MTF2 (Fig. 2B, Supplementary Fig. 2H). Although a substantial fraction of MTF2-bound regions was not called as JARID2 peaks, inspection of the ChIP-seq signal revealed detectable JARID2 occupancy at many of these loci (Supplementary Fig. 2I). These regions generally exhibited lower levels of both MTF2 and JARID2 enrichment compared with the shared JARID2-MTF2 target regions, suggesting that the apparent absence of JARID2 on MTF2-bound loci primarily reflects weaker binding or limitations in peak calling rather than the existence of distinct MTF2- and JARID2-bound subsets of genes. Consistent with recent literature, within the shared JARID2-MTF2 target regions, JARID2 and MTF2 occupancy levels were positively correlated, suggesting coordinated recruitment or stabilization of PRC2-associated complexes at a subset of Polycomb target loci (7,8) (Supplementary Fig. 2J).

To determine how dynamic changes in H3K27me3 and JARID2 chromatin occupancy are translated into transcriptional output, we integrated JARID2 and H3K27me3 ChIP-seq with RNA-seq during naïve exit (Fig. 2G). In the context of a global reduction in H3K27me3, regions exhibiting a relatively greater loss of H3K27me3 were associated with transcriptional activation, whereas genes linked to regions with comparatively smaller reductions in H3K27me3 remained repressed. Conversely, loci showing relatively smaller increases in JARID2 occupancy were associated with activation, while those with above-average gains of JARID2 were preferentially silenced. In contrast, analysis of absolute ChIP-seq signal intensities showed the expected steady-state negative association between higher JARID2 or H3K27me3 enrichment and lower expression levels (Supplementary Fig. 2K). Thus, while absolute occupancy reflects basal repression, transcriptional responses during naïve exit are better explained by relative redistribution of JARID2 and H3K27me3 than by their absolute abundance.

Together, these observations reveal an unexpected divergence between global PRC2.2 targeting and catalytic output during naïve exit, while indicating that local transcriptional responses are associated with relative redistribution of JARID2 and H3K27me3 across developmentally responsive targets.

### A core set of shared *Jarid2* and H3K27me3 targets regulate productive naïve-to-formative transition

JARID2 has been proposed to function as a recruitment factor for PRC2.2. Given the opposing global dynamics observed during the naïve-to-formative transition, with increasing JARID2 occupancy and decreasing H3K27me3 levels, this relationship is initially paradoxical (Fig. 2A-C). We therefore performed differential binding analysis using DiffBind and asked whether loci that preferentially gain JARID2 during naïve exit are selectively shielded against the global loss of H3K27me3 and whether some loci exhibit an absolute gain of H3K27me3 signal (Supplementary Fig. 3A, Supplementaty Table 3).

To address this, we classified genomic regions based on their relative JARID2 and H3K27me3 dynamics during naïve exit (Fig. 3A, Supplementary Fig. 3B). Given the global increase in JARID2 occupancy, regions were stratified according to whether they exhibited higher-than-average gain (relative gain), lower-than-average gain (relative loss), or average change (relative maintenance) in JARID2 binding relative to the global trend. Consistent with the expected repressive role of JARID2, regions showing a relative loss of JARID2 occupancy were associated with increased expression during naïve exit, whereas regions exhibiting greater-than-average JARID2 gain were associated with transcriptional silencing (Fig 3B). At the global level, regions with relatively increased JARID2 showed a concomitant gain of SUZ12 and H3K27me3, whereas regions with comparatively reduced JARID2 gain exhibited a reduction of SUZ12 and H3K27me3 occupancy (Fig. 3A, C, Supplementary Fig. 3B). A similar pattern was observed when stratifying regions based on H3K27me3 dynamics, with loci exhibiting smaller losses (relative gain) of H3K27me3 being associated with transcriptional repression (Supplementary Fig. 3B). This relative, centered stratification was necessary to decouple locus-specific regulatory changes from the global shift in *Jarid2* and H3K27me3 occupancy during differentiation, which otherwise obscures functional relationships with gene expression (Supplementary Fig. 3D).

**Figure 3:**
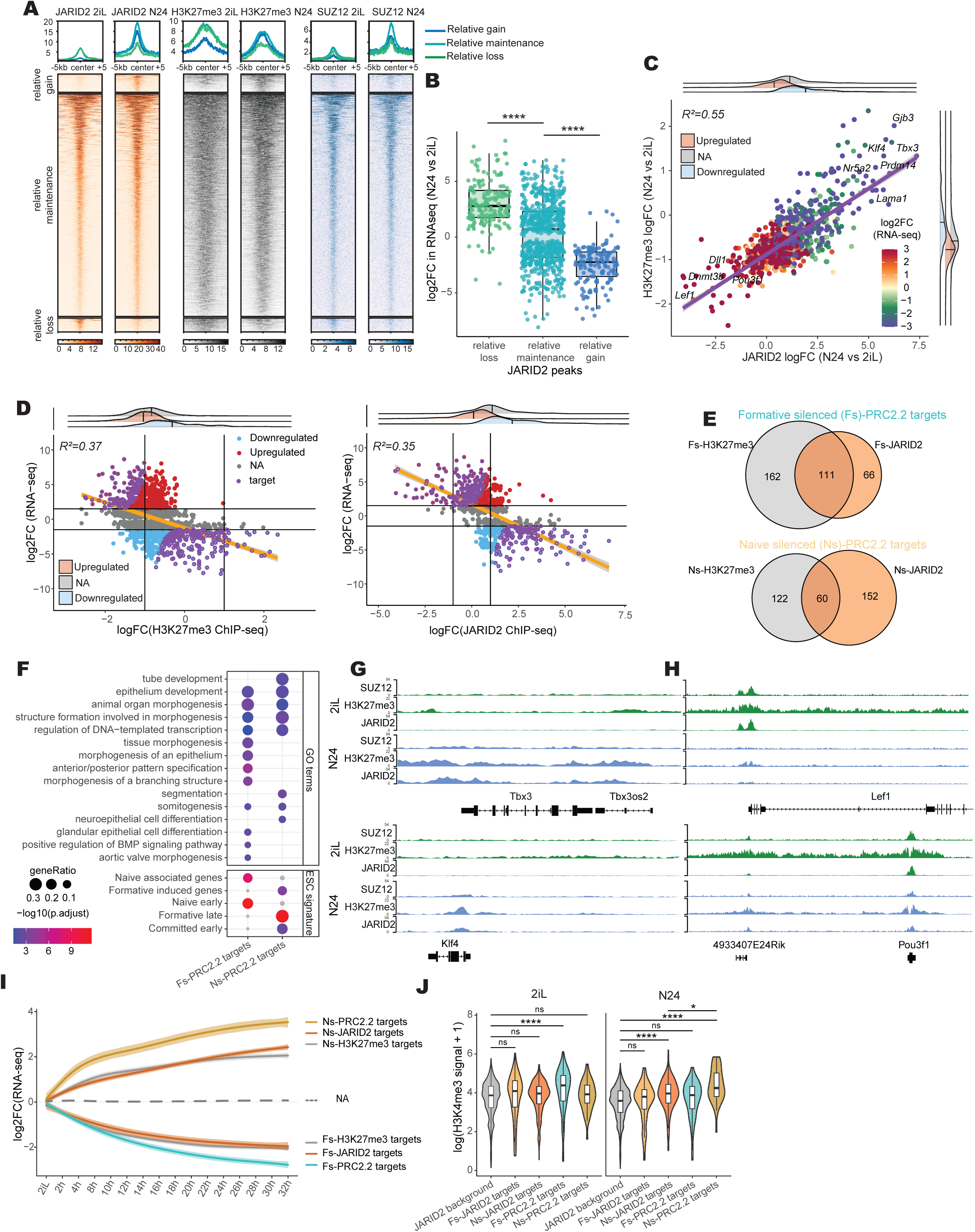
(**A**) Heatmaps and density plots showing ChIP-seq signal for JARID2, H3K27me3, and SUZ12 in 2iL and 24 h after the onset of differentiation, generated using deepTools. Regions were grouped according to their JARID2 occupancy dynamics during differentiation, as determined by DiffBind, as significantly (relatively) gained, lost, or maintained. DiffBind log2 fold-change values were re-centered before visualization. Density plots use the same scale across both time points, whereas heatmaps were independently scaled for each time point. Unscaled heatmaps are shown in supplementary fig 3B. (**B**) Boxplot shows the corresponding log2 fold change in gene expression during differentiation for the genes associated with these regions. (**C**) Scatter plot comparing JARID2 and H3K27me3 log2 fold changes during differentiation, as determined by DiffBind, for genomic regions co-occupied by both features. Regions colored according to the corresponding gene expression behavior during WT differentiation. Density plots show the distributions of JARID2 (top) and H3K27me3 (right) log2 fold changes for regions associated with genes that are upregulated, downregulated, or unchanged during differentiation. (**D**) Scatter plots comparing H3K27me3 log fold changes determined by DiffBind with the log2 fold changes of the corresponding genes in RNA-seq during differentiation. The density plot shows the distribution of H3K27me3 log2 fold changes for genes that are upregulated, downregulated, or unchanged during differentiation. Genes identified as H3K27me3 targets by the mixture model are highlighted in purple. The same analysis is shown on the right for JARID2. (**E**) Euler diagrams showing the overlap between genes identified as positive or negative H3K27me3 and JARID2 targets by the mixture model. (**F**) Gene Ontology biological process enrichment analysis of PRC2.2 core targets that are gained (top) or lost (bottom) during differentiation. (**G**) Genome browser tracks showing representative naive genes with JARID2, H3K27me3, and SUZ12 signal in 2iL and 24 h after the onset of differentiation. (**H**) Genome browser tracks as in (G) for representative formative genes. (**I**) Expression dynamics of H3K27me3, JARID2, or co-target genes across the RNA-seq differentiation time course from(18). (**J**) Quantified H3K4me3 dynamics of JARID2 or PRC2.2 target genes in 2iL (left) and 24 hours after the onset of differentiation. Statistical significance is indicated as follows: ns, not significant (p ≥ 0.05); * p < 0.05; ** p < 0.01; *** p < 0.001; **** p < 0.0001.

Coordinated PRC2 dynamics were associated with distinct transcriptional outcomes. Regions gaining JARID2 and H3K27me3 were linked to transcriptional repression, whereas regions losing both features were associated with transcriptional activation (Fig. 3C). Notably, the coordination between JARID2 and H3K27me3 was more pronounced at the level of fold changes during naïve exit than at steady-state occupancy in either naïve or differentiation conditions, where correlations between absolute signal intensities of JARID2 and H3K27me3 were comparatively weaker (Fig. 3C, Supplementary Fig. 3E). This indicates that PRC2 components are more tightly coupled in their dynamic redistribution than in their basal chromatin occupancy. Notably, a small number of regions exhibited an absolute increase in H3K27me3 during the transition to formative pluripotency, some of which are associated to key naïve marker genes such as *Tbx3*, *Klf2* and *Klf4* (Supplementary Fig. 3A).

Although coordinated changes in JARID2, H3K27me3, and gene expression were evident at the population level, not all PRC2-bound loci exhibited concordant chromatin and transcriptional responses. We therefore sought to identify the subset of genes in which coordinated changes in PRC2 occupancy are most likely to reflect direct functional transcriptional regulation. To this end, we applied a four-component mixture model, integrating changes in JARID2 occupancy and H3K27me3 levels with gene expression changes during naïve exit (Fig. 3D, Supplementary Fig. 3F-H, Supplementary table 4) (Klein et al., 2014; Göllner et al., 2017). This analysis defined 273 genes that gained H3K27me3 and 177 genes that relatively gained JARID2 binding and underwent transcriptional silencing during naïve exit. These genes we referred to as formative silenced (Fs-)H3K27me3 or JARID2 targets, respectively. Conversely, 182 genes relatively reduced H3K27me3 and 212 genes reduced JARID2 binding while showing transcriptional activation during naïve exit. This gene set we referred to as naïve silenced (Ns-) H3K27me3 or JARID2 targets, respectively (Supplementary table 4). A set of 111 genes gained both JARID2 binding and H3K27me3 and undergo transcriptional silencing during the transition to the formative state and is hereafter referred to as fs-PRC2.2 targets. 60 genes that lose both features and are transcriptionally activated during formative state acquisition, are referred to as ns-PRC2.2 targets (Fig. 3E).

Fs-PRC2.2 targets were enriched for canonical naïve pluripotency regulators, such as *Tbx3*, *Klf4*, *Prdm14*, and general developmental control genes (3,4,18,27) (Fig. 3F-H, Supplementary table 2). In contrast, Ns-PRC2.2 targets were enriched for formative pluripotency-associated factors (e.g. *Lef1*, *Oct6*, *Wt1*, *Vrtn*) and transcriptional regulators (25,28,29). Consistent with a prominent role in orchestrating the naïve-to-formative transition, genes within the PRC2.2 categories exhibited larger and more rapid expression changes during differentiation than genes associated exclusively with H3K27me3 or JARID2 (Fig. 3I). Specifically, Ns-PRC2.2 genes were induced earlier and to higher levels, whereas fs-PRC2.2 genes underwent faster and more pronounced repression across a naïve exit time course.

To characterize H3K4me3 at PRC2.2 target groups, we quantified its enrichment at Fs- and Ns-JARID2 targets, and Ns- and Fs-PRC2.2 targets (Fig. 3J; Supplementary Fig. 3I). As background we used shared JARID2 targets which are not part of the Ns- and Fs-target groups. H3K4me3 was elevated at Fs-PRC2.2 targets in 2iL, when these genes are expressed, and at Ns-PRC2.2 targets at N24, when they are activated. At N24, H3K4me3 was higher at Ns-PRC2.2 targets than at Ns-JARID2 targets. Thus, H3K4me3 enrichment tracks the transcriptionally active state of these target groups.

Together, these findings identify two classes of PRC2.2-responsive targets that are either activated or repressed during naïve exit and undergo coordinated chromatin and transcriptional remodeling. This demonstrates that dynamic redistribution of JARID2 and H3K27me3 is concentrated on a restricted set of genes potentially involved in controlling the transition from naïve-to-formative pluripotency.

### JARID2 is required for H3K27me3 remodeling at dynamically regulated PRC2.2 targets

The coordinated redistribution of JARID2 and H3K27me3 during naïve exit suggested that JARID2 might actively direct locus-specific remodeling of Polycomb domains. We therefore asked whether the H3K27me3 dynamics observed during differentiation require *Jarid2*. To address this, we performed quantitative H3K27me3 ChIP-seq in wild-type and *Jarid2* knockout cells under naïve conditions and at N24 (Supplementary Fig. 4A). Previous studies reported reduced H3K27me3 at subsets of PRC2 target genes following JARID2 loss, although the extent of this effect in undifferentiated ESCs has varied across studies (16,30). In our spike-in-calibrated ChIP-seq, *Jarid2* knockout cells showed reduced H3K27me3 signal genome-wide in 2iL (Fig. 4A, Supplementary Fig. 4B, Supplementary table 3). During differentiation of *Jarid2* KO ESCs, H3K27me3 levels further decreased. N24 levels of H3K27me3 in *Jarid2* KOs remained reduced compared with wild type (Fig. 4A). Loss of *Jarid2* resulted in a stronger decrease of H3K27me3 levels at loci bound by JARID2, in both naïve and formative states, whereas H3K27me3 positive regions not bound by JARID2 in wild-type cells were less affected (Fig. 4B, C). Mostly naïve, but also some formative regulatory genes were represented among these JARID2-sensitive targets (Supplementary Fig. 4C, D, Supplementary table 2), suggesting that *Jarid2* is involved in differentiation-associated remodeling of Polycomb target loci. Furthermore, the effect of *Jarid2* loss at N24 was strongly correlated with H3K27me3 changes observed during wild-type differentiation (Fig. 4D), indicating that *Jarid2* is a key regulator of dynamic H3K27me3 acquisition at newly formed repressive domains during naïve exit.

**Figure 4:**
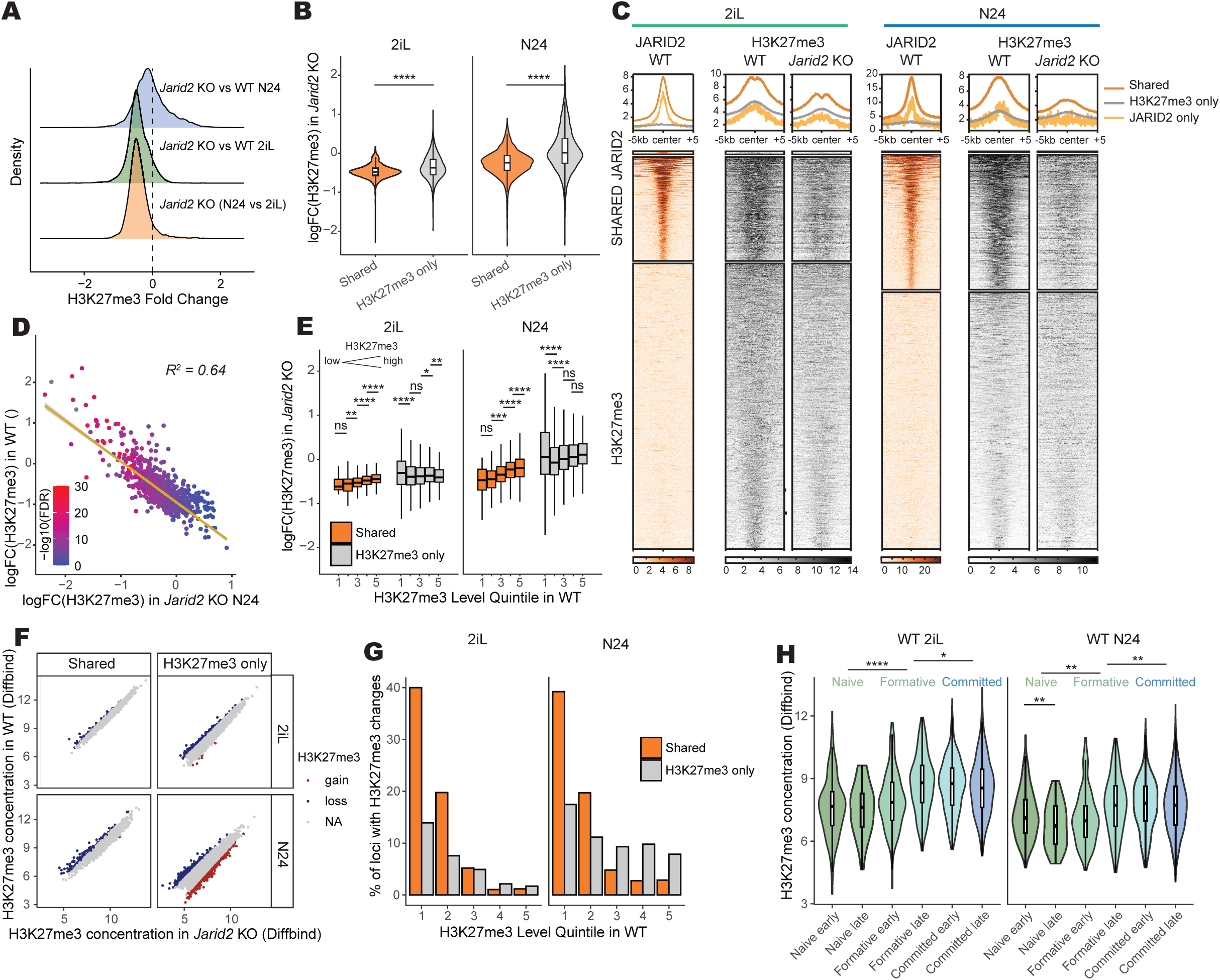
(**A**) Density plots showing the distribution of H3K27me3 log2 fold changes in *Jarid2* KO versus WT ESCs in 2iL and 24 h after the onset of differentiation. (**B**) Violin plots showing H3K27me3 log2 fold changes computed by DiffBind in *Jarid2* KO versus WT ESCs in 2iL (left) and 24 h after the onset of differentiation (right), divided according to regions bound by JARID2 and H3K27me3 or by H3K27me3 alone in WT cells. Statistical significance is indicated as follows: ns, not significant (p ≥ 0.05); * p < 0.05; ** p < 0.01; *** p < 0.001; **** p < 0.0001. (**C**) Heatmaps and density plots showing JARID2 and H3K27me3 ChIP-seq signal in WT and JARID2 KO ESCs in 2iL (left) and 24 h after the onset of differentiation (right), generated using deepTools. Regions were grouped according to their occupancy by JARID2, H3K27me3, or both. (**D**) Scatter plot comparing H3K27me3 log2 fold changes in JARID2 KO versus WT ESCs at 24 h after the onset of differentiation with H3K27me3 log2 fold changes during WT differentiation. (**E**) As in (B), with H3K27me3 peaks divided into five equally sized groups based on peak rank. Binning was performed independently for 2iL and 24 h after the onset of differentiation. Statistical significance is indicated as follows: ns, not significant (p ≥ 0.05); * p < 0.05; ** p < 0.01; *** p < 0.001; **** p < 0.0001. (**F**) Scatter plot showing H3K27me3 concentrations in *Jarid2* KO versus WT ESCs, as determined by DiffBind. Peaks are colored according to whether H3K27me3 was gained or lost in the KO. (**G**) Bar plot showing the percentage of loci with significant changes in H3K27me3 in *Jarid2* KO cells in 2iL (left) and 24 h after the onset of differentiation (right). (**H**) Violin plots showing WT H3K27me3 concentration values during differentiation for regions associated with gene sets stratified according to their order of activation during WT mESC differentiation, as defined by (27). Statistical significance is indicated as follows: ns, not significant (p ≥ 0.05); * p < 0.05; ** p < 0.01; *** p < 0.001; **** p < 0.0001.

To determine whether sensitivity to *Jarid2* depletion simply reflected differences in basal H3K27me3 abundance, we stratified H3K27me3-positive loci into quintiles according to their H3K27me3 levels in wild-type cells, under both 2iL and N24 conditions (Supplementary Fig. 4E).

Loci with the lowest H3K27me3 enrichment, exhibited the largest changes following *Jarid2* loss, both in 2i and at N24 (Fig. 4E, F). Moreover, loci within the lower H3K27me3 quintiles were the most likely to shift between quintiles upon *Jarid2* loss, whereas highly enriched loci remained comparatively stable (Fig. 4G). This behavior was also observed during wild-type differentiation: Low-H3K27me3 loci displayed greater variability in H3K27me3 levels than highly enriched regions and were more likely to transition between H3K27me3 quintiles (Supplementary Fig. 4F-H), indicating that weaker Polycomb targets constitute an intrinsically dynamic subset of the Polycomb landscape. Most affected loci shifted between neighboring H3K27me3 quintiles rather than undergoing large-amplitude changes, indicating that Polycomb remodeling during naïve exit primarily involves low-amplitude quantitative redistribution of H3K27me3 levels between existing target loci rather than complete gain or loss of high intensity chromatin domains.

Despite the pronounced chromatin changes upon *Jarid2* deletion, alterations in H3K27me3 were only weakly reflected at the transcriptional level (Supplementary Fig. 4J, K). Loci exhibiting the strongest *Jarid2*-dependent loss of H3K27me3 were not necessarily associated with the greatest increases in gene expression, indicating that the relationship between H3K27me3 depletion and transcriptional derepression is highly context dependent and not absolute in *Jarid2* mutant ESCs.

Given that loci with low H3K27me3 levels were the most dynamic during differentiation and the most sensitive to *Jarid2* loss, we hypothesized that H3K27me3 abundance in the naïve state might preconfigure the timing of future gene activation. Specifically, we reasoned that genes associated with highly enriched H3K27me3 domains would remain repressed until later stages of differentiation, whereas loci with lower H3K27me3 levels would be activated earlier. Consistently, we found that genes associated with highly enriched H3K27me3 domains in 2i were preferentially linked to late differentiation programs, whereas loci with lower H3K27me3 levels were enriched for genes activated earlier during the naïve-to-formative transition (Fig. 4H). Consistent with the expected output of H3K27me3 redistribution, loci that gained H3K27me3 during differentiation were preferentially associated with naïve pluripotency genes, whereas loci that lost H3K27me3 were enriched for regulators of post-implantation pluripotency (Supplementary Fig. 4L).

Together, these findings reveal an association between H3K27me3 abundance in naïve cells and the timing of gene activation during the naïve-to-formative transition: genes associated with lower H3K27me3 tend to be activated earlier, whereas those associated with higher levels are enriched for later differentiation programs. The lower-H3K27me3 group also represents a more dynamic, JARID2-sensitive subset of Polycomb targets.

### Labile low-H3K27me3 targets are preferentially JARID2-dependent and predict transcriptional responsiveness during naïve exit

Given that loci with low H3K27me3 levels were the most dynamic during differentiation and the most sensitive to *Jarid2-*loss, we asked whether this labile target class might also account for the focused transcriptional consequences of *Jarid2* depletion. Globally, changes in H3K27me3 levels between the naïve and formative states induced by *Jarid2* loss showed only a weak correlation with corresponding changes in gene expression. However, this apparent disconnect masked a clearer relationship within the fs-PRC2.2 target genes identified above in Fig. 3D (Fig. 5A).

**Figure 5:**
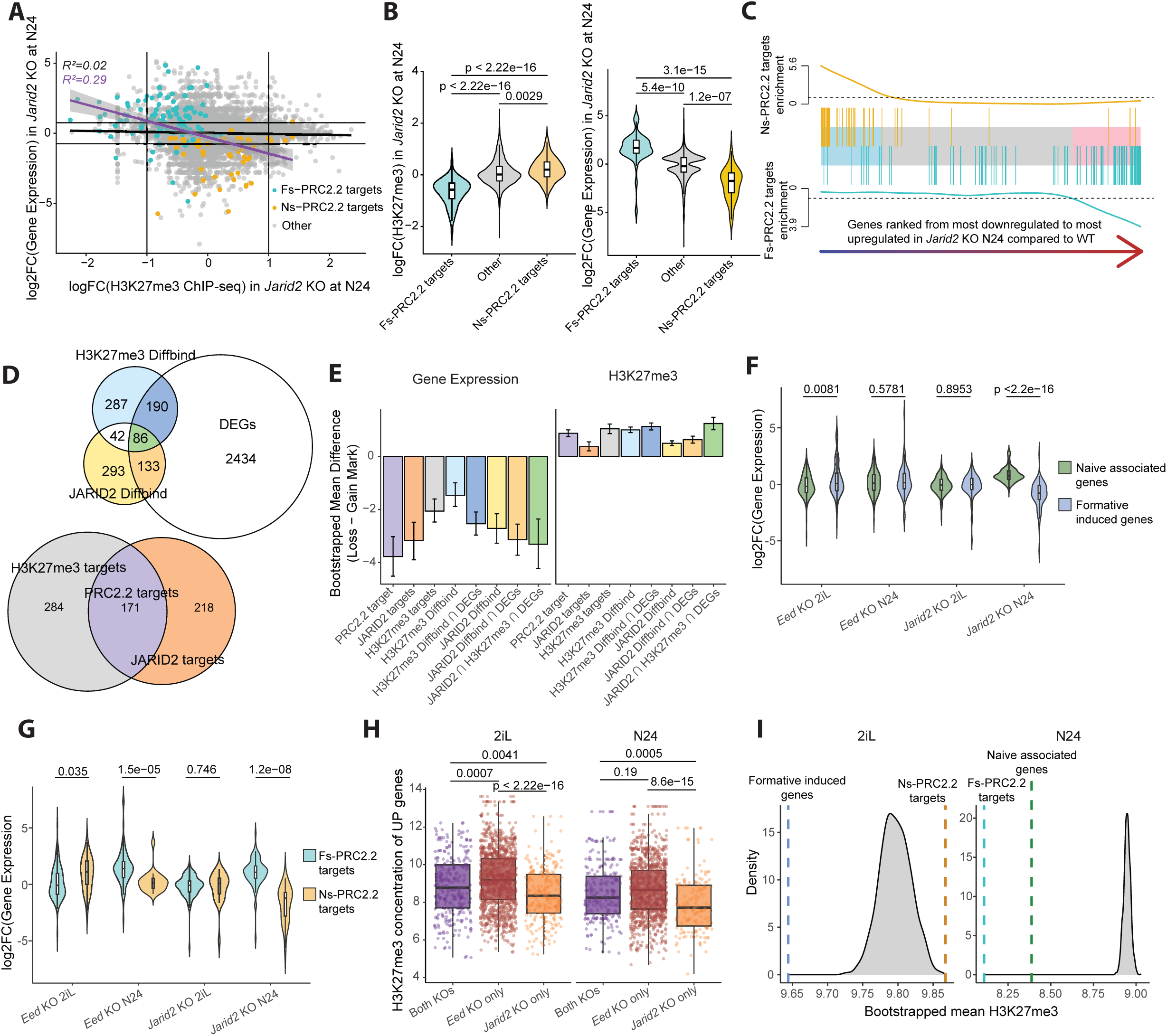
(**A**) Scatter plots comparing H3K27me3 log2 fold changes determined by DiffBind with RNA-seq log2 fold changes of the corresponding genes in *Jarid2* KO ESCs 24 h after the onset of differentiation. Regression lines are shown for all genes (black) and PRC2.2 targets (purple). (**B**) Violin plots showing H3K27me3 log2 fold changes (left) and gene expression log2 fold changes (right) in *Jarid2* KO versus WT ESCs 24 h after the onset of differentiation for PRC2.2 targets and background regions or genes. (**C**) Barcode plot showing enrichment of PRC2.2 target genes among the most differentially expressed genes in *Jarid2* KO ESCs 24 h after the onset of differentiation. (**D**) Euler diagrams showing the overlap between JARID2 and H3K27me3 target genes identified by the mixture model (bottom), and between JARID2 and H3K27me3 differentially bound peaks and genes differentially expressed during WT differentiation (top). (**E**) Bar plots showing bootstrapped mean differences and 95% confidence intervals (10,000 iterations) between gain- and loss-associated gene categories for gene expression (left) and H3K27me3 levels (right) in *Jarid2* KO versus WT ESCs 24 h after the onset of differentiation. (**F**) Violin plots showing gene expression log2 fold changes in *Eed* KO and *Jarid2* KO versus WT ESCs in 2iL and 24 h after the onset of differentiation for naive-associated and formative-induced genes. (**G**) As in (F), for PRC2.2 target gene categories. (H) Boxplots showing WT H3K27me3 levels, as determined by DiffBind, at gene groups upregulated in *Jarid2* KO, *Eed* KO, or both, in 2iL and 24 h after the onset of differentiation. (I) Bootstrapped distributions (1,000 iterations) of mean H3K27me3 levels, as determined by DiffBind, across H3K27me3 loci in WT ESCs in 2iL (left) and 24 h after the onset of differentiation (right). Dashed lines indicate the observed mean for loci associated with the indicated gene groups.

In the absence of *Jarid2*, fs-PRC2.2 targets failed to acquire H3K27me3 and exhibited significant transcriptional derepression (Fig. 5B). Consistent with their central role during naïve exit and the essential role of *Jarid2* to recruit PRC2 activity to functionally relevant target loci, both naïve- and formative-silenced PRC2.2 targets were among the most strongly deregulated genes in *Jarid2* knockout cells at N24 (Fig. 5C).

We next compared the PRC2.2 target classes identified by our mixture model with conventional stratifications based on intersections of chromatin-mark changes and transcriptional response. For each classification, we compared the response between genes assigned to the corresponding gain/downregulated and loss/upregulated target classes, asking which stratification maximized the difference in logFC between the two groups at N24 in *Jarid2* KO cells (Fig. 5D, E, Supplementary Fig. 5A, B).

Conventional intersections, such as combining gained JARID2 and H3K27me3 occupancy with transcriptional repression, captured subsets of loci affected by *Jarid2* loss. While some of these classifications produced larger differences in H3K27me3 logFC, the mixture-model-defined PRC2.2 target classes produced the largest separation in gene-expression logFC: PRC2-gained targets showed greater upregulation following *Jarid2* loss, whereas PRC2-lost targets showed greater downregulation. Therefore *Jarid2*-dependent regulation of transcription is most evident within a functionally defined PRC2.2 target gene programme rather than being broadly dictated by global H3K27me3 redistribution or chromatin-mark-based categories.

We next asked whether the transcriptional effects of *Jarid2* loss simply reflect dependence on H3K27me3. To test this, we examined the behaviour of naïve-, formative, and PRC2.2 target genes in *Eed* KO cells, where H3K27me3 is globally absent. In *Eed* KO cells, naïve-associated and formative-induced genes showed only mild misregulation at N24, whereas *Jarid2* KO cells showed a marked delay, with naïve-associated genes retained and formative-induced genes not induced (Fig. 5F). At the level of core PRC2.2 targets, formative-silenced targets failed to be repressed in both mutants, whereas naïve-silenced targets were activated normally only in Eed KO (Fig. 5G). Thus, complete loss of H3K27me3 does not reproduce the delay seen in *Jarid2* KO cells.

Our finding that low-H3K27me3, JARID2-bound loci undergo the strongest JARID2-dependent chromatin remodelling prompted us to ask whether these loci are also preferentially sensitive to Jarid2 loss at the transcriptional level. To address this, we stratified genes based on their differential expression in *Jarid2* KO, *Eed* KO, or both (Fig. 1E), and examined their basal H3K27me3 levels. We found that regions associated to genes upregulated in the *Jarid2* KO display, on average, lower levels of H3K27me3 than genes exclusively dysregulated in the *Eed* KO, with genes affected in both conditions showing intermediate levels (Fig. 5H). Conversely, downregulated genes showed the opposite trend (Supplementary Fig. 5C), indicating that transcriptional responsiveness to *Jarid2* loss is inversely related to basal H3K27me3 levels.

Consistently, Fs-PRC2.2 targets and naïve-associated genes exhibited much lower H3K27me3 levels at N24 compared with a bootstrapped background, and were among the most strongly deregulated genes upon *Jarid2* loss (Fig. 5I). In contrast, Ns-PRC2.2 and Formative induced genes targets displayed relatively average or higher H3K27me3 levels in naïve conditions, and were derepressed upon *Eed* loss, where H3K27me3 is depleted, but not upon *Jarid2* deletion (Fig. 5G, I). Together, these findings indicate that JARID2 sensitivity is specified by the quantitative Polycomb state of a locus rather than by PRC2.2 target status per *se*.

Our data indicate that JARID2 directs redistribution of PRC2 activity at a subset of labile Polycomb targets. Because JARID2 recruitment is not absolutely dependent on PRC2 or H3K27me3 (10), we next asked whether PRC2 catalytic activity nevertheless contributes quantitatively to stabilizing JARID2 occupancy during naïve exit. To address this, we performed *Jarid2* ChIP-seq in *Eed* KO cells under both 2i/LIF and N24 conditions (Supplementary Fig. 5D, E, Supplementary table 3). Consistent with previous reports, JARID2 occupancy was largely preserved in the absence of EED. However, we observed a general quantitative reduction in JARID2 binding, particularly in 2i/LIF, indicating that although H3K27me3 is dispensable for JARID2 recruitment, it contributes to stabilizing JARID2 occupancy at a subset of genomic loci in the naïve state.

Together, these results suggest that *Jarid2*-dependent regulation is most impactful at a subset of labile PRC2 targets characterized by relatively low or intermediate H3K27me3 levels, where PRC2.2 activity appears to fine-tune transcriptional responsiveness during differentiation rather than acting uniformly across all Polycomb loci.

### Distinct transcriptional outcomes of *Jarid2* and *Eed* loss reflect PRC2 tuning versus H3K27me3 ablation

Our data establish *Jarid2* as a key regulator of dynamic H3K27me3 redistribution during naïve exit; yet loss of *Jarid2* and loss of the PRC2 core component *Eed* produced remarkably distinct transcriptional phenotypes. This apparent discrepancy raised the question of whether *Jarid2* acts through PRC2 activity or exerts additional PRC2-independent functions. To distinguish between these possibilities, we examined the genetic relationship between *Jarid2* and *Eed* by epistasis analysis. To this end, we generated reciprocal *Jarid2*/*Eed* double knockout (dKO) cells (Fig. 6A). The order of gene disruption had no discernible effect (Fig. 6B, C, Supplementary Fig. 6A, B). PCA revealed that, despite the clear separation between *Eed* and *Jarid2* single knockouts in both 2i and N24 conditions, dKO cells closely resembled *Eed*-deficient cells at the transcriptome-wide level (Supplementary Fig. 6B, C). Differential expression analysis confirmed the extensive overlap between *Eed* KO and dKO transcriptional states, in contrast to the distinct profile observed in *Jarid2* KO cells (Fig. 6D, Supplementary table 1). Differentially expressed genes in *Eed* KO and dKO cells showed near-identical regulation in 2i and also at N24 (Fig. 6E, Supplementary Fig. 6D). This epistatic relationship was also evident for genes deregulated in *Jarid2* mutants (Supplementary Fig. 6E) and for direct chromatin targets co-bound by JARID2 and H3K27me3 (Fig. 6F), indicating that loss of *Eed* completely masks the transcriptional consequences of *Jarid2* deletion.

**Figure 6:**
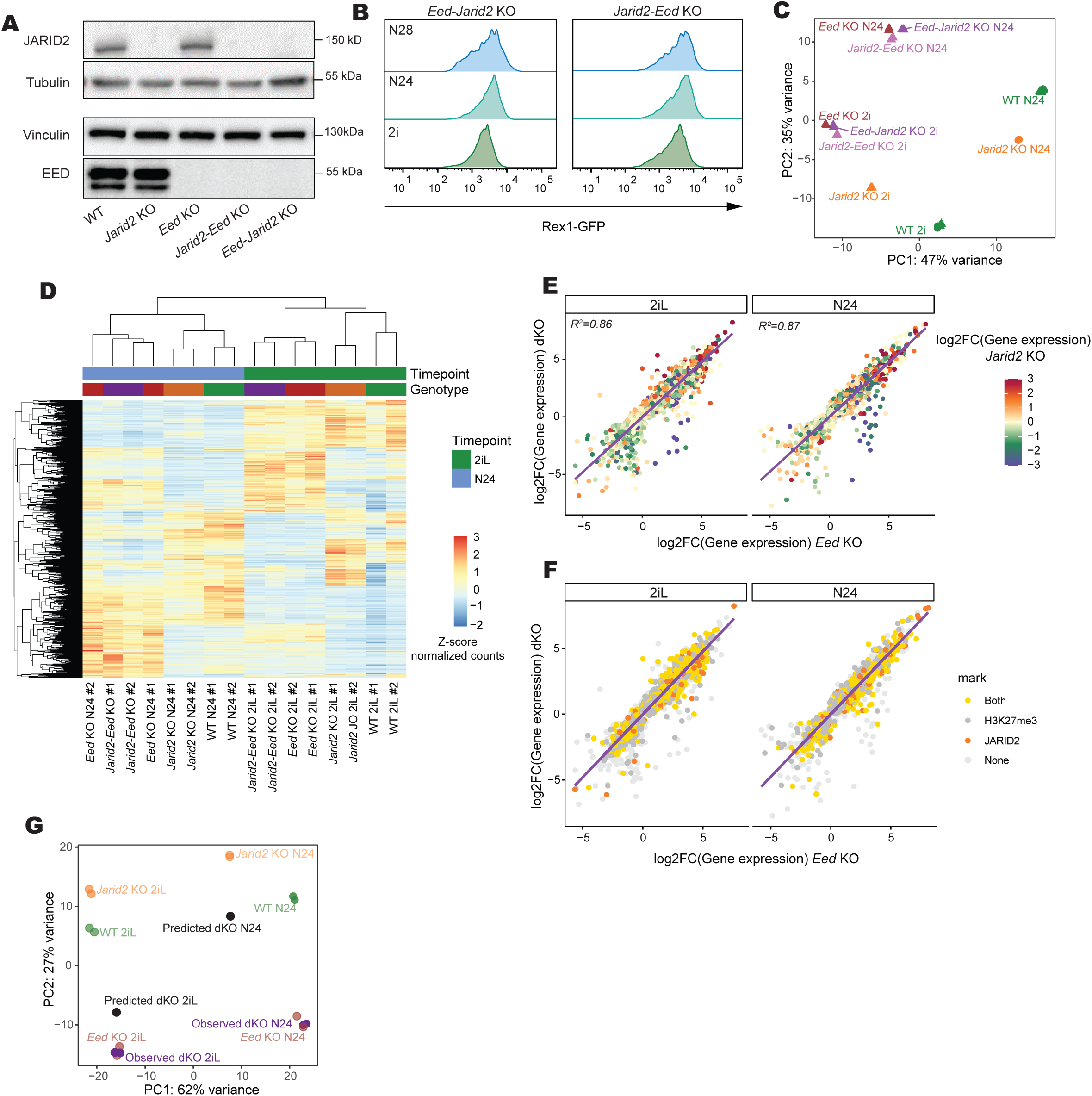
(**A**) Western blot analysis of JARID2 and EED in the indicated cell lines, with ACTIN and VINCULIN as a loading control. (**B**) Flow cytometry analysis of Rex1-GFP in the indicated double-knockout cell lines cultured in 2i and at 24 and 28 h after the onset of differentiation. (**C**) PCA based on the 500 most variable genes across the indicated cell lines. Point shapes indicate sequencing batches. (**D**) Heatmap showing genes differentially expressed during WT differentiation and in *Jarid2* KO, *Eed* KO, and *Jarid2*–*Eed* double-KO ESCs relative to WT in 2iL and 24 h after the onset of differentiation. Genes and cell lines were hierarchically clustered. (**E**) Scatter plots comparing gene expression log2 fold changes in *Eed* KO versus WT and *Jarid2*–*Eed* double KO versus WT in 2iL (left) and 24 h after the onset of differentiation (right). Points are colored according to gene expression log2 fold changes in JARID2 KO ESCs. (R) indicates the Pearson correlation coefficient. (**F**) As in (E), with points colored according to the presence of H3K27me3, *Jarid2*, both features, or neither mark across the indicated conditions. (**G**) PCA based on the 500 most variable genes in the observed knockout cell lines, with the predicted *Jarid2*–*Eed* double-KO position estimated using an additive model.

To further test whether *Jarid2* and *Eed* quantitatively contribute independently to transcriptional regulation, we modeled the expected outcome of combined perturbation using a strict additive expression model. Gene expression changes in dKO cells deviated strongly from this prediction in both 2iL and N24 (Fig. 6G), and the predictive additive state clustered as an outgroup from the dKOs cluster (Supplementary Fig. 6F). This demonstrates that *Jarid2* and *Eed* are not genetically independent and indicates that there is no additional quantitative contribution of *Jarid2* loss in the absence of *Eed*.

Together, these results reveal near-complete epistasis of *Eed* over *Jarid2*, demonstrating that the transcriptional functions of *Jarid2* depend on an intact PRC2 complex.

Together, these findings show that naïve exit involves opposing global changes in JARID2 occupancy and H3K27me3, while transcriptional responses are associated with relative redistribution of these features at a restricted set of developmentally responsive targets. Despite their markedly different single-mutant phenotypes, *Eed* loss masked the transcriptional effects of *Jarid2* loss in double-mutant cells. This epistasis places the transcriptional effects examined here within an EED-containing PRC2 context and is consistent with JARID2 modulating PRC2 deployment during the naïve-to-formative transition.

## DISCUSSION

Our study reveals an unexpected separation between global and local Polycomb behavior during the exit from naïve pluripotency. As cells transition from the naïve to the formative state, JARID2 occupancy increases globally whereas H3K27me3 levels decline. Despite these inverse global dynamics, transcriptional responses are not explained by absolute H3K27me3 abundance. Instead, loci that relatively gain JARID2 and H3K27me3 are preferentially silenced, whereas loci that relatively lose both features are activated. These findings support a model in which transcriptional rewiring during naïve exit is linked to the relative redistribution of PRC2 activity across selected loci rather than to absolute changes in chromatin mark abundance.

This model extends our current understanding of PRC2 subcomplex function during developmental transitions. Previous work established that PRC2 exists in distinct PRC2.1 and PRC2.2 assemblies with different accessory factors and partially distinct modes of chromatin engagement (7,17), and identified JARID2 as a cofactor that promotes PRC2 targeting and activity (15,16,30,31). Our findings show that increased JARID2 during naïve exit does not maintain global H3K27me3 in the face of declining PRC2 core subunits. Instead, JARID2 appears to redistribute limited PRC2 catalytic activity toward a subset of transcriptionally responsive loci. In this way, PRC2.2 does not simply reinforce bulk Polycomb repression but helps bias where PRC2 activity is deployed during an early embryonic cell fate transition.

A key consequence of this redistribution is that Polycomb regulation is concentrated on a restricted set of shared JARID2-H3K27me3 targets enriched for regulators of naïve and formative gene expression. These targets show tighter coupling between chromatin and transcriptional changes than is evident genome-wide and account for a substantial proportion of the transcriptional effects of *Jarid2* loss. JARID2-dependent establishment of Polycomb repression at genes active in ESCs has also been reported during neural and cardiac differentiation (17). Our findings extend the study of JARID2-associated Polycomb regulation to the naïve-to-formative transition and identify naïve- and formative-silenced PRC2.2 target groups with coordinated chromatin and transcriptional changes during wild-type differentiation. Following *Jarid2* loss, however, H3K27me3 and gene expression changes are only weakly correlated overall, suggesting that chromatin alterations are not uniformly accompanied by transcriptional responses. These observations underscore the importance of interpreting quantitative chromatin remodeling in a locus-specific context.

Our data further indicate that loci responsive to quantitative PRC2-activity changes are defined by chromatin context. PRC2.2 targets with low or intermediate H3K27me3 are the most dynamic during naïve exit, the most sensitive to *Jarid2* loss, and the most likely to shift quantitatively between H3K27me3 states. In contrast, highly enriched loci remain comparatively stable during differentiation or upon *Jarid2*-loss. We therefore propose that core PRC2.2 targets are functionally heterogeneous, with a more labile subset requiring ongoing JARID2-dependent stabilization and a more stable subset remaining relatively buffered against fluctuations in PRC2-activity. H3K27me3 amplitude in the naïve state also predicts the timing of future gene activation. Low-amplitude loci are preferentially associated with genes activated early during naïve exit, whereas highly enriched loci are associated with later activation programmes. Thus, the naïve Polycomb landscape appears not only repressive, but also predictive of future regulatory behavior. JARID2-dependent stabilization may be particularly important at these weaker loci, where it can buffer premature activation while preserving the capacity for rapid remodeling.

Previous work compared *Eed*-, *Jarid2*- and *Mtf2*-deficient ESCs during embryoid-body differentiation and found distinct lineage outcomes (9). Our study extends this comparison using isogenic mutants under matched naïve and N24 conditions and by examining double mutants. Under our conditions, Eed loss destabilizes the naïve state in 2i without LIF and disrupts productive exit from pluripotency, whereas *Jarid2* deficiency has little effect on naïve self-renewal but compromises the transition to the formative state. The effects of *Eed* loss on naïve cells are, however, context-dependent: *Eed*-null ESCs can be maintained in FCS/LIF and 2i/LIF despite global H3K27me3 loss, while showing derepression of lineage marker genes, extraembryonic programmes and endogenous retroviruses, as well as expanded developmental potential (23,32,33). Acute *Eed* depletion in preimplantation embryos also increases formative markers such as *Otx2* and *Tcf15* without reducing *Nanog* or *Sox2* (34). Together, these findings support a role for PRC2 in restricting alternative developmental programmes and preserving orderly progression, rather than an absolute requirement for naïve self-renewal. The reduced stability of *Eed*-deficient cells in 2i without LIF, indicated by Rex1-GFP downregulation, further highlights the influence of culture conditions on this phenotype.

The genetic comparison also helps resolve the apparent paradox that Eed and Jarid2 loss produce strikingly different transcriptional phenotypes. Double-mutant analysis reveals near-complete epistasis of *Eed* over *Jarid2*: *Eed* loss largely masks the transcriptional effects of Jarid2 loss under the conditions tested. We therefore find no evidence here for a separate PRC2-independent transcriptional programme driven by *Jarid2*. This epistasis does not, however, isolate H3K27me3 catalytic activity from other EED-dependent PRC2 functions; JARID2 has also been implicated in CBX7-containing PRC1 recruitment and chromatin interactions (8). Whereas *Eed* loss abolishes global H3K27me3, *Jarid2* loss does not remove EED and is associated with more focused changes in chromatin and transcription at responsive targets. The distinct single-mutant phenotypes are therefore consistent with different perturbations of *Eed*-dependent Polycomb regulation, allowing *Jarid2* loss to have consequential transcriptional effects without phenocopying *Eed* loss.

Together, our findings support a model in which extensive global chromatin remodeling coexists with selective, locus-specific transcriptional changes during developmental transitions. Relative changes in JARID2 and H3K27me3, against their respective global trends, are associated with transcriptional rewiring at a subset of responsive targets during naïve exit. In this model, JARID2 contributes to the quantitative regulation of Polycomb-associated chromatin at these loci. More broadly, the distinction between global chromatin trends and locus-specific responses may also be useful when interpreting other developmental transitions.

## METHODS

### Cell culture

Mouse embryonic stem cells (ESCs) were cultured on gelatin-coated (Sigma-Aldrich, G1890) plates in DMEM high-glucose medium (Sigma-Aldrich, D5671) supplemented with 10% FBS (Gibco, 10270-106), 2 mM L-Glutamine (Sigma-Aldrich, G7513), 0.1 mM NEAA (Sigma-Aldrich, M7145), 1 mM Sodium Pyruvate (Sigma-Aldrich, S8636), 10 µg/ml penicillin-streptomycin (Sigma-Aldrich, P4333), 55 µM β-mercaptoethanol (Fisher Scientific, 21985-023), 10 ng/ml LIF (batch tested, in-house) and 2i (1.5 μM PD0325901 and 3 μM CHIR99021), referred to here as ES DMEM-2i medium. ESCs were passaged every second day and routinely tested negative for mycoplasma infection.

All cell lines used in this study were derived from a parental cell line carrying a Rex1-GFPd2 reporter (destabilised version of the GFP transgene (GFPd2) under control of the endogenous Rex1 promoter) and a Cas9 transgene (EF1alpha-Cas9 cassette targeted to the Rosa26 locus (RC9 cells). Cells lacking *Jarid2* or *Eed* (*Jarid2* KO and *Eed* KO) had been generated previously. *Jarid2*- and *Eed*-rescue cell lines were generated by cloning the *Jarid2* and *Eed* coding sequence (amplified by PCR from RC9 genomic DNA) into a pCAG-3xFLAG-empty-pgk-hph vector, respectively.

### Monolayer differentiation

ESCs were plated on gelatin-coated plates at a final density of 1 × 10^4^ cells/cm^2^ in N2B27 medium (1:1 mix of DMEM/F12 (Gibco, 21331020) and Neurobasal medium (Gibco, 21103049) supplemented with N2 (homemade), B27 Serum-Free Supplement (Gibco, 17504-044), 2 mM L-Glutamine (Sigma-Aldrich, G7513), 0.1 mM NEAA (Sigma-Aldrich, M7145), 10 µg/ml penicillin-streptomycin (Sigma-Aldrich, P4333), 55 µM β-mercaptoethanol (Fisher Scientific, 21985-023)) and 2i (1 μM PD0325901 and 3 μM CHIR99021), here referred to as N2B27-2i medium. The following day, cells were washed with PBS and medium was exchanged to either N2B27 without 2i to induce differentiation for the indicated time, or to fresh N2B27-2i for undifferentiated controls.

### Histone isolation

Trypsinized ESCs cells were washed once with ice-cold PBS and pelleted at 1000g for 5 min at 4°C. For lysis, ESCs cells were resuspended in 1 ml Histone Lysis buffer (100mM Tris-HCl ph 6.5, 50mM sodium bisulfite, 1% Triton X-100, 10mM MgCl2, 8.6% sucrose) and centrifuged at 1000g for 5min at 4°C. The lysis step was repeated two times, after which the pellet was washed once in Histone Wash Buffer (100mM Tris-HCl pH 7.4, 13mM EDTA) and resuspended in 100μ H_2_O and histones were acid extracted in 0.4N H_2_SO_4_ (2μl in 100μl) on ice for one hour. After 15min centrifugation at full speed at 4°C, histones were precipitated from the supernatant in 10 volumes acetone per volume supernatant overnight at -20°C. Precipitated histones were washed twice, air-dried and resuspended in 30μl H_2_O. After quantification by a Bradford Protein Assay (BioRad), 2μg histones were loaded on a 16% SDS-gel. Immunoblotting was conducted as described below.

### Western blot

After the indicated amount of time in differentiation (N2B27-based) or control (N2B27-2iL-based) medium conditions, cells were washed with PBS and harvested in 1x RIPA buffer (Sigma-Aldrich, 20-188) supplemented with Complete Mini EDTA-free protease inhibitor cocktail (Roche, 04693159001) and PhosSTOP (phosphatase inhibitor cocktail (Roche, 04906845001). Protein extraction was performed by incubating the samples on ice for 15 min and then collecting the supernatant after centrifugation at 14,000 × *g* at 4 °C for 30 min. Protein concentration was determined using a Bradford Assay (Bio-Rad). Eight to twenty µg whole cell lysates were separated on 8–16% SDS–PAGE gels (depending on the molecular weight of the target proteins) and subsequently blotted on 0.2 µm nitrocellulose membranes (Amersham). Membranes were blocked at RT for 1 h with 5% milk diluted in PBS (Sigma-Aldrich, P4417) containing 0.1% Tween-20 (PBS-T). Primary antibodies were incubated overnight at 4 °C or for 1 h at room temperature (RT). Secondary antibodies were incubated for 1 h at RT. The following primary antibodies were diluted in PBS-T containing 5% milk and used 1:1000 for anti-Jarid2 (rabbit; CST, 12594), 1:1000 for anti-Eed (rabbit; CST, 51673), 1:1000 for anti-H3K27me3 (rabbit; Millipore, 07-449), 1:5000 for anti-Tubulin (mouse; Sigma-Aldrich, T8203), and 1:10,000 for anti-Vinculin(H-10) (mouse; Santa Cruz Biotechnology, sc-25336). Secondary antibodies were diluted in 5% milk and used 1:10,000 for anti-rabbit IgG (Amersham, NA934) and 1:15,000 for anti-mouse IgG (goat; Santa Cruz Biotechnology, sc-2064). Chemiluminescence signal was detected using the ECL Select detection kit (GE Healthcare, GERPN2235) with a ChemiDoc system (Bio-Rad).

### PRC2 subunit KO differentiation - Quantseq

For analyzing the effect of mutations of *Jarid2 Eed* and double KOs on exit from pluripotency KO ESCs were plated at a density of 1x104 cells/cm2 in N2B27-2i and N2B27-2iLIF and grown for 24h. To differentiate cells, medium was switched to N2B27 and cells were grown for another 24h after which RNA was isolated using the RNeasy Mini Kit (Qiagen). Libraries were made from 500ng high-quality RNA using the Quantseq 3’ mRNA-Seq Library Prep Kit FWD for Illumina (Lexogen) according to the manufacturer’s instructions.

Libraries were quantified using qPCR according to the Quantseq Library Prep Kit and with the included primers, pooled and quality checked using an Agilent Bioanalyzer DNA High Sensitivity Assay (Agilent). Multiplexed samples were sequenced on a HiSeq2500 machine to generate single end reads of 50bp read length.

### Chromatin immunoprecipitation

ESCs cells were plated at a density of 10^4^ cells/cm2 in 15cm plates in the appropriate culture conditions. Cells grown in 2iL and after 24h of differentiation in N2B27 were crosslinked with 1% FA for 10min at RT. Crosslinking was quenched with 0,125M Glycine and incubated 5min at RT. Cells were washed with PBS once, scraped in 5ml PBS on ice and transferred to serum-coated 15ml tubes. After 10min centrifugation at 500g, PBS was discarded and pellets were snap frozen in liquid nitrogen and stored at -80°C or sonicated immediately.

SDS-buffer (100mM NaCl, 50mM Tris-Cl pH 8.0, 5mM EDTA pH 8.0, 0.5% SDS) and Triton-buffer (100mM Tris-Cl pH 8.6, 100mM NaCl, 5mM EDTA pH 8.0, 5% Triton X-100) were mixed at a 2/1 ratio for IP-buffer and Complete Protease Inhibitor (Roche) was added (1 tab was dissolved in 1ml water and used as 50x stock). For sonication pellets were resuspended in 400μl IP-buffer per 15cm dish and incubated 10min on ice. Samples were sonicated 10+5+5 cycles in the Diagenode Bioruptor Pico at 30 sec ON/OFF cycles. 1μl of chromatin diluted with 92μl PBS and 4μl 5M NaCl was decrosslinked at 65°C overnight. Next day samples were treated with RNaseA and 0,2mg/ml Proteinase K for 1,5h and 1h, respectively. Decrosslinked DNA was purified by MinElute PCR purification kit (Qiagen) with an elution volume of 40μl. Concentration was measured with the Nanodrop and size determined with the Agilent Bioanalyzer. For H3K27me3 ChIP 10μg chromatin/DNA equivalent was mixed with 25ng *Drosophila* spike-in (Active Motif), 0.8μg spike-in antibody and 5μg antibody against H3K27me3 (Active Motif) according to the manufacturers recommendations (Egan et al., 2016). Chromatin was diluted to 500μl final volume and incubated o/n rotating at 4°C. 30μl of protein A Dynabeads per IP were washed once with IP buffer added to the IPs and incubated 3h at 4C rotating at 12rpm. After binding, beads were washed thrice with Low Salt Wash buffer (50mM HEPES pH 7.5, 140mM NaCl, 1% Triton X-100), once with High Salt Wash buffer (50mM HEPES pH 7.5, 500mM NaCl, 1% Triton X-100) and once with TE buffer. To all wash solutions Protease Inhibitor was added and for washing tubes were turned three times while in the magnetic rack. For elution 200μl of Elution buffer (1% SDS, 100mM NaHCO3) was added to the beads and to the prepared inputs and incubated for 40min rotating at RT. 8μl 5M NaCl were added and samples were decrosslinked at 65°C overnight. RNA and proteins were degraded by incubation with RNaseA and Proteinase K. DNA was purified with the MinElute PCR purification kit. 1-10ng DNA was used for library prep with the NEBnext Ultra II DNA library prep kit. PCR amplification was done according to the manufacturer’s protocol. Libraries were checked on an Agilent Bioanalyzer and quantified by qPCR using the NEBnext library quantification kit. Pooled libraries were then checked on an Agilent Fragment Analyzer before sequencing on an Illumina HiSeq 2500 (V4) to generate 40 million single end reads of 50bp length.

### RNA quantification

RNA samples of differentiated and self-renewing ESCs cells were sequenced using QuantSeq (Lexogen, see above) and quantified as described. Reads were trimmed with bbduk (version 35.92). Quality control was performed using fastQC (version 0.11.5). Transcripts were mapped to the mm10 mouse reference genome using STAR (version 2.5.3). After indexing with samtools (version 1.3) reads in genes were counted using HTSeq-count (version 0.6.0). Counts were subjected to differential expression analysis.

### Differential expression analysis

Differential gene expression analysis was performed using DESeq2 (Love, Huber et al., 2014). Heatmaps were generated using the *pheatmap* package (10.32614/CRAN.package.pheatmap). Euler diagrams were created using *eulerr* (v6.1.0) (10.32614/CRAN.package.eulerr). Gene Ontology (GO) enrichment analysis was performed using a custom implementation of the enrichGO function from *clusterProfiler* (v4.10.0) (10.18129/B9.bioc.clusterProfiler), adapted to assess the enrichment of custom terms derived from (18) and (27). Principal component analysis (PCA) was performed on variance-stabilizing transformation (VST)-transformed, DESeq2-normalized RNA-seq counts. To account for batch effects, the data were adjusted using the removeBatchEffect function from the *limma* (v3.58.1) package prior to PCA visualization. Barcode plots were also generated using *limma*.

### ChIPseq analysis

#### Read processing

NEBnext ultra II libraries with dual barcodes were sequenced to approximate 40 million reads per sample. Reads were trimmed using cutadapt (2.8) and mapped to mm10 with bowtie2 (2.3.5.1) (35) using the default parameters. H3K27me3 reads were additionally aligned to dm6 with bowtie (2.3.5.1) to generate bam files for spike-in normalization. Reads were filtered for uniquely mapping reads using samtools (36) view (1.10) –F –q 1.

### Spike-In normalization of H3K27me3 data

Uniquely mapped reads served as input for QuasR (1.3.0) (37) to generate fixed-step bigwig files of the mm10 alignments of all ChIPs and inputs. These fixed-step bigwigs were normalized with ChIPSeqSpike (1.9.0) (38) based on the dm6 bam files. Comparison of the R package ChIPSeqSpikeInFree (39) with the real spike-in data yielded similar results, making ChIPSeqSpikeInFree suitable for normalization of ChIPseq data without the use of spike-ins. Jarid2 ChIPseq normalization factors were calculated with *ChIPSeqSpikeInFree*.

### Quantification of ChIPseq signal

ChIP-seq signal quantification was performed either over specific regions of interest or across the genome using genomic bins based on the mm10 mouse reference genome. Signal tracks in bigWig format were converted to bedGraph format using bigWigToBedGraph and subsequently to BED format. Signal intensities were quantified over the genomic regions of interest using the bedmap function from BEDOPS, applying the --sum option to calculate the summed signal across each region.

### Peak calling

Peak calling was performed separately for H3K27me3 and JARID2 using EPIC (40) and Genrich (https://github.com/jsh58/genrich), respectively. H3K27me3-enriched regions were identified using EPIC, which is optimized for the detection of broad enrichment domains. JARID2 peaks were identified using Genrich with the -a 500 parameter. Reproducibility between biological replicates was assessed using the R package *idr2d* (v1.4.0;(41)), applying the estimate_idr1d function. Peaks passing IDR filtering were retained for downstream analyses.

### Peak analysis

Differential binding analysis was performed using the DiffBind R package to identify differences in ChIP-seq enrichment between experimental conditions. Peak sets were compared across datasets, and genomic overlaps were determined using the GenomicRanges package in R. Peak annotation, genomic feature distribution analysis, and visualization were performed using ChIPseeker (42).

### Visualization

Bigwig files were generated by Deeptools (3.5.0) (43). bamCoverage with –normalizeBy RPKM – scaleFactor [calculated scale factor] –extendReads 150 –bs 10 –smoothLength 30 –centerReads. Bigwig files were uploaded to usegalaxy.org and sent to UCSC main for visualization. Browser snapshots were generated using the view function of the UCSC genome browser. Heatmaps and profile plots were generated using deeptools. Bed files of clustered ChIPseq signals were derived by calling –outFileSortedRegions on kmeans clustered heatmaps. Transcription start sites of candidate genes were downloaded as .bed files from the UCSC table browser. Venn diagrams of peak overlaps were generated with *ChIPpeakAnno* (3.24.1) (44).

### RNAseq and ChIPseq integration

ChIP-seq peaks were assigned to genes using a custom R function based on *GenomicRanges (45)*, *GenomicFeatures*, and *org.Mm.eg.db* (10.18129/B9.bioc.org.Mm.eg.db), using the mm10 reference genome. Peaks overlapping multiple genes were assigned to all corresponding genes. H3K27me3 peak regions were extended by 5 kb upstream and downstream prior to annotation, whereas JARID2 peaks were annotated using their original coordinates. For each gene, the peak with the maximum absolute ChIP-seq fold change was selected for integration with RNA-seq differential expression results.

To identify candidate direct targets, ChIP-seq fold changes were median-centred and multiplied by the corresponding RNA-seq log2 fold changes to generate a composite score. These scores were subjected to Bayesian mixture modelling using the bayesMixModel function from *epigenomix (46)*. The model comprised four components: two normal distributions representing the null component and two exponential distributions representing negative and positive effects, respectively (normNull = c(2,3), expNeg = 1, expPos = 4). Initial standard deviations for the normal components were set to 0.5 and 1, while the initial rates of the exponential components were both set to 0.5. Gamma prior parameters for the variance and exponential rate parameters were set to shape and scale values of 10 and 0.01, respectively. All four mixture components were assigned equal prior probabilities (π = 0.25), with sdAlpha = 1. The Bayesian model was run for 20,000 burn-in iterations (Supplementary Fig. 3H), followed by 80,000 Markov chain Monte Carlo iterations, retaining every fiftieth iteration (thin = 50). Component assignments were determined using the maximum a posteriori classification (method = "mode").

### Statistical analysis

Statistical analyses were performed in R. Normality of the data was assessed with Shapiro–Wilk test and homogeneity of variance with Levene’s test. For comparisons between two groups, two-sided Student’s t-test was used. Welch’s correction was applied when variances were unequal, and Mann–Whitney U test was used when data was not normally distributed. For comparisons among more than two groups, one-way ANOVA with Tukey’s post-hoc test was used, or Kruskal–Wallis test with an appropriate post-hoc test when the assumptions were not met. Correlations were assessed with Pearson’s correlation coefficient. For bootstrap analyses, observations were resampled with replacement 1,000 to 10,000 times, as indicated, and the statistic of interest (a mean or a difference between means) was recalculated in each resample. For comparisons with a background, the observed value of a test set was compared with the bootstrapped distribution of the background. Random seeds were fixed for reproducibility.

## Data availability

Data for MTF2 ChIP-seq were downloaded from GEO (GSM5974636, GSM5974637). ScRNAseq of ESCs differentiation was taken from Cerron-Alvan et al., 2026; hESC RNAseq differentiation timecourse was downloaded from Rossignoli et al., 2026 (GSE284370).

## Author Contributions

MP and AL performed experiments, analyzed data, designed analysis and wrote the manuscript, LMCA performed experiments, ML analyzed data, supervised the study and wrote the manuscript.

## Acknowledgements

We thank Kitti Dóra Csályi, Thomas Sauer and Endre Kiss from the Max Perutz Laboratories FACS Facility for expert support. Next generation sequencing was performed at the Vienna Biocenter Core Facilities (VBCF). We thank all members of the Leeb lab for critical comments and technical support. ChatGPT (OpenAI, GPT-6.2) was used to improve the clarity of language and to adapt code in existing analysis scripts. The authors directed the use of the tool, reviewed and verified its output, and take full responsibility for the final manuscript and analyses.

---

**Supplementary figure 1:**
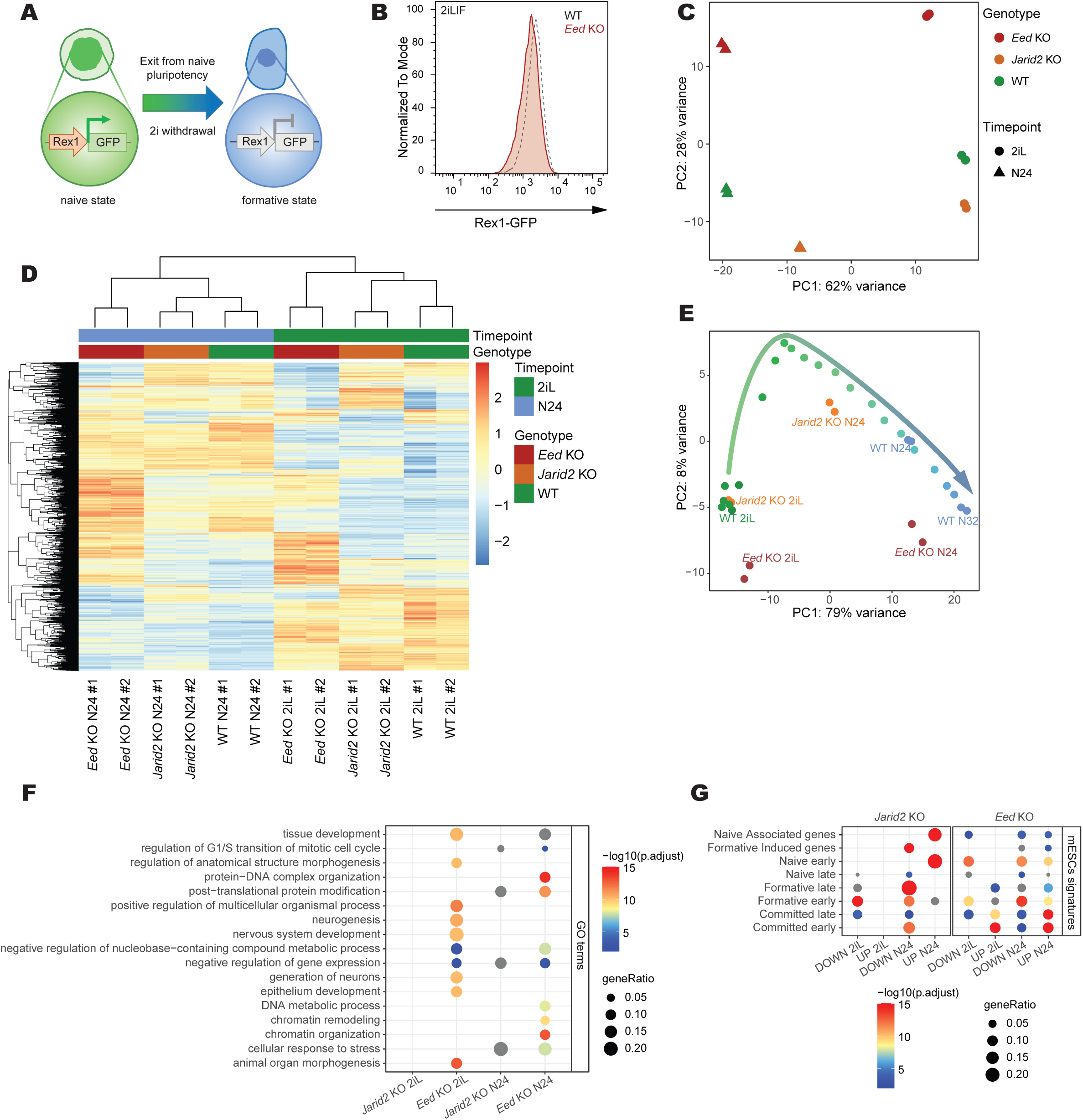
(**A**) Schematic of the differentiation assay using RC9 (Rex1-GFP; constitutively expressing *Cas9*) ESCs. (**B**) Density plot showing flow cytometry data from WT and *Eed* KO ESCs cultured in 2iL medium. (**C**) Principal component analysis (PCA) based on rlog-transformed DESeq2-normalized expression values from WT, *Jarid2* KO, and *Eed* KO ESCs cultured in 2iL and 24 h after the onset of differentiation. (**D**) Heatmap showing Z-score-normalized DESeq2 expression values for the union of differentially expressed genes identified in *Jarid2* KO and *Eed* KO ESCs, as shown in Figure 1, in WT, *Jarid2* KO, and *Eed* KO ESCs cultured in 2iL and 24 h after the onset of differentiation. Hierarchical clustering was performed on rows and columns using Euclidean distance and complete linkage. (**E**) PCA based on naive-associated gene expression, integrating the indicated cell lines with a naive-to-formative RNA-seq expression time course from Lackner et al. (2021). (**F**) Gene Ontology biological process enrichment analysis for genes misregulated in *Jarid2* KO or *Eed* KO ESCs, in 2iL or 24 hours after the onset of differentiation. (**G**) Same as (F) but overrepresentation was conducted on ESCs differentiation-relevant sets, defined in (18,27).

**Supplementary figure 2:**
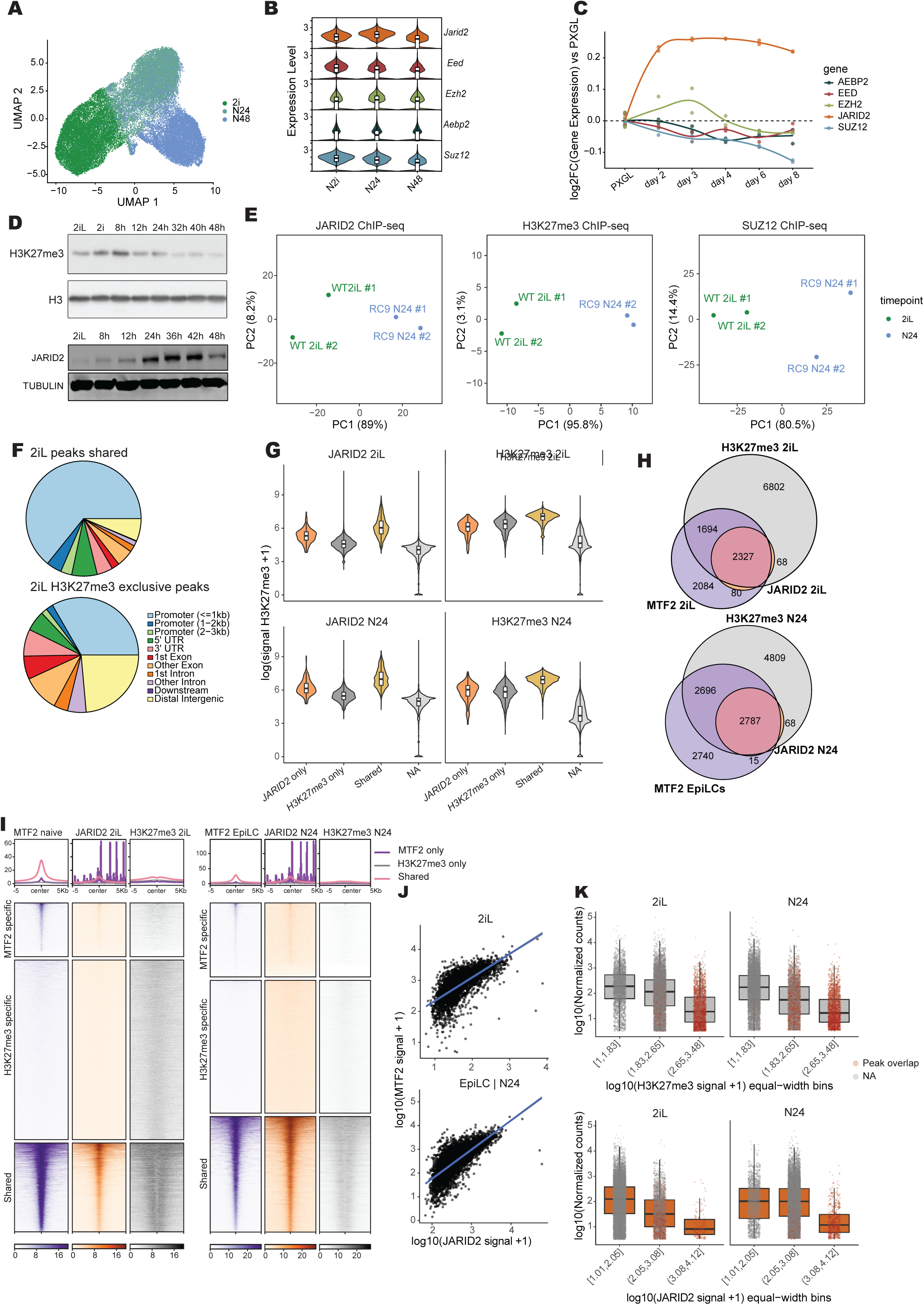
(**A**) UMAP representation of the naive-to-formative transition based on single-cell RNA-seq data from WT ESCs from (25). (**B**) Expression of PRC2.2 subunits in the single-cell RNA-seq dataset shown in (A) in naive medium (2i) and 24 and 48 h after the onset of differentiation. (**C**) Expression of PRC2 subunits across the human RNA-seq differentiation time course from (26). (**D**) PCA based on log2-normalized ChIP-seq read counts across differentially bound peaks according to DiffBind for JARID2 (left), H3K27me3 (middle), and SUZ12 (right) in WT ESCs cultured in 2iL or 24 h after the onset of differentiation (**E**) Western blot analysis of H3K27me3 (up) and JARID2 (down) during WT differentiation. (**F**) Pie charts showing genomic features annotated by ChIPseeker for regions co-occupied by JARID2 and H3K27me3 (top) or bound by H3K27me3 only (bottom) in 2iL. (**G**) Violin plots showing quantification of the data presented in Figure 2B. (**H**) Euler diagrams showing the overlap between JARID2, H3K27me3, and MTF2 peaks in 2iL (top) and 24 h after the onset of differentiation (bottom). MTF2 ChIP-seq data correspond to naive and epiblast-like cell (epiLC) ESCs, as described in Figure 2. (**I**) Heatmaps and density plots showing ChIP-seq signal for JARID2 and H3K27me3 in 2iL (left) and 24 h after the onset of differentiation (right), generated using deepTools. MTF2 ChIP-seq data from naive and epiLC ESCs were obtained from (8). Regions were grouped according to their occupancy by MTF2, H3K27me3, or both. (**J**) Dot plots showing JARID2 and MTF2 signal across MTF2 peaks in 2iL (top) and 24 h after the onset of differentiation (bottom). (**K**) Boxplots showing H3K27me3 (top) or JARID2 (bottom) signal across three equally sized bins defined according to the signal intensity of the respective chromatin mark in 2iL (left) and 24 h after the onset of differentiation (right).

**Supplementary figure 3:**
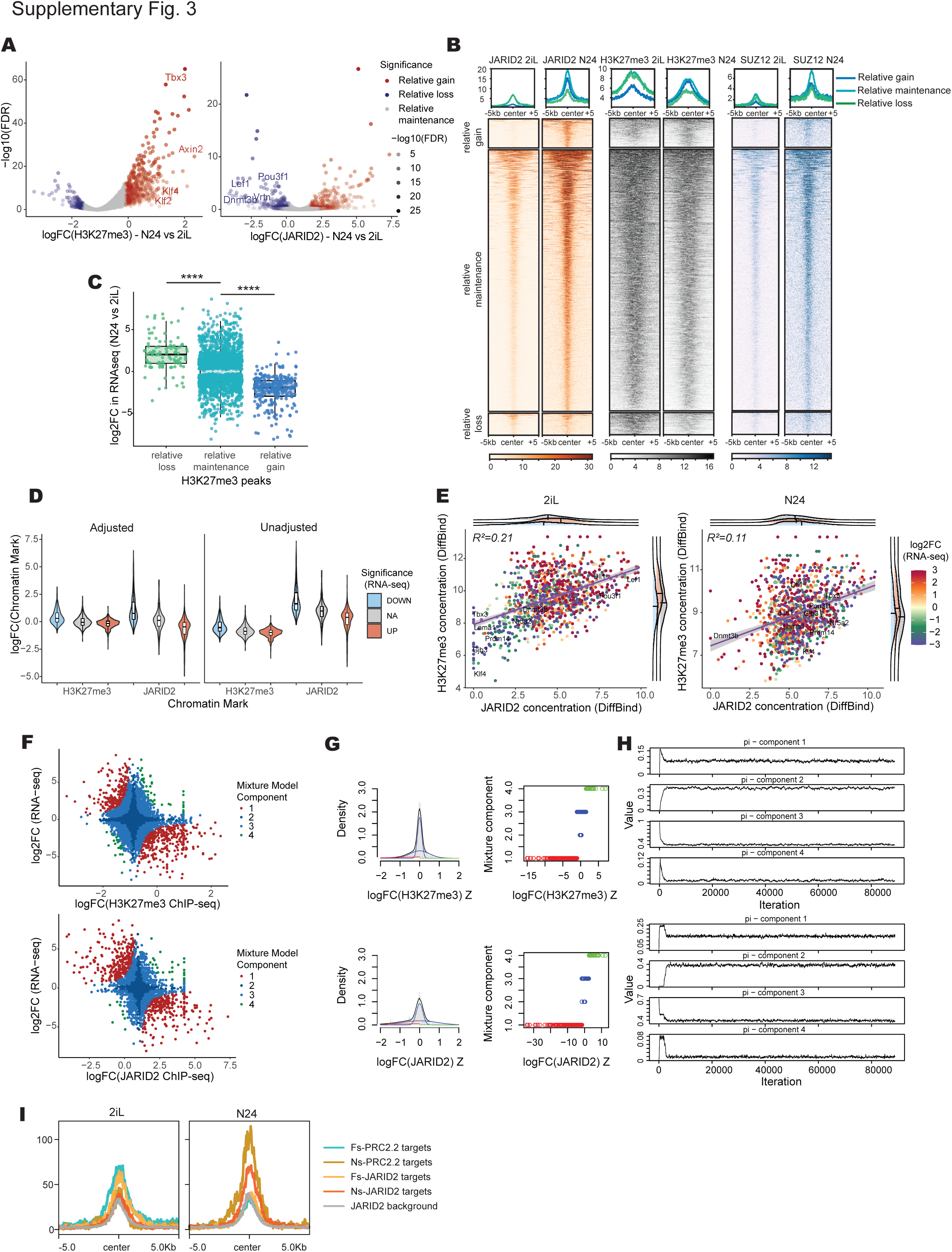
**(A**) Volcano plots showing JARID2 (left) and H3K27me3 (right) log2 fold changes during differentiation, as determined by DiffBind. Regions are colored according to whether they were classified as gained or lost after re-centering the DiffBind values. (**B**) Heatmaps showing JARID2 and H3K27me3 ChIP-seq signal as in Figure 3A, using a common scale across the two time points. (**C**) Boxplots as in Figure 3A, with regions stratified according to their H3K27me3 occupancy dynamics during differentiation. (**D**) Violin plots showing JARID2 and H3K27me3 log2 fold changes for regions associated with genes that are transcriptionally upregulated, downregulated, or unchanged during differentiation. Left, values after re-centering; right, unadjusted values. (**E**) Scatter plots showing JARID2 versus H3K27me3 log2 fold changes, as determined by DiffBind, for regions co-occupied by both features in 2iL (left) and 24h after the onset of differentiation (right). Regions are colored according to the expression behavior of their associated genes during differentiation. Density plots show the distributions of JARID2 and H3K27me3 log2 fold changes for regions associated with genes that are upregulated, downregulated, or unchanged. (**F**) Scatter plots comparing H3K27me3 (top) or JARID2 (bottom) log2 fold changes with the RNA-seq log2 fold changes of the corresponding genes. Dots are coloured according to their classification by the mixture model. (**G**) Mixture-model fitting and classification for H3K27me3 (top) and JARID2 (bottom). Left, histograms showing the distribution of *Z*, calculated as the product of the standardized differences in transcription and ChIP-seq values, overlaid with the fitted mixture density and the densities of the individual components. Right, observed *zᵢ* values coloured according to their mixture-model classification. (**H**) Trace plots of model parameters after fitting the mixture model to the H3K27me3 (top) and JARID2 (bottom) datasets. (**I**) Density plots showing ChIP-seq signal for H3K4me3 for the specified groups in 2iL (left) and 24 h after the onset of differentiation (right), generated using deepTools.

**Supplementary figure 4:**
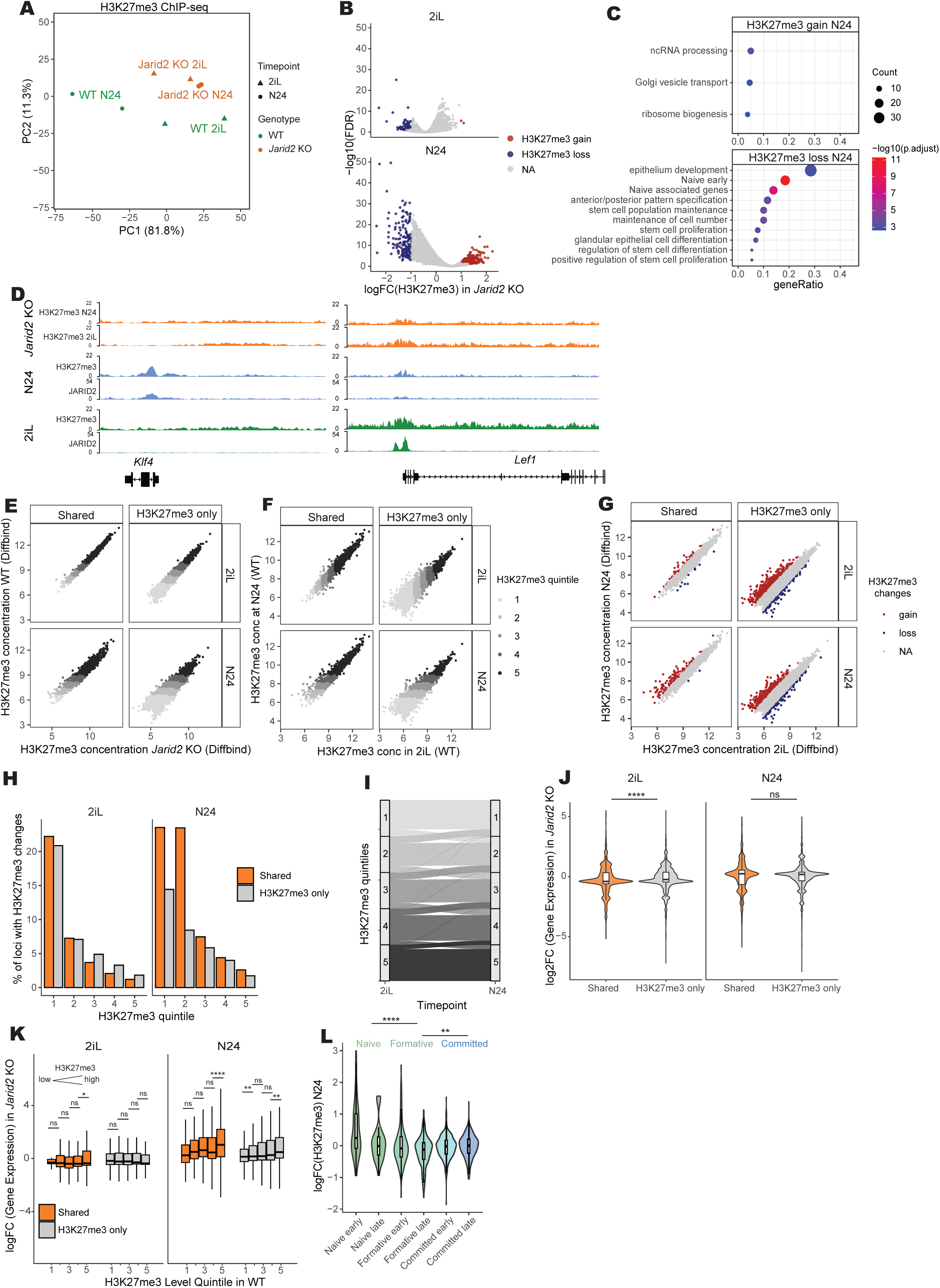
(**A**) PCA based on log2-normalized ChIP-seq read counts across differentially bound peaks according to DiffBind for H3K27me3 in WT ESCs, as well as *Jarid2* KO ESCs. (**B**) Volcano plots showing differential H3K27me3 binding in *Jarid2* KO versus WT ESCs in 2iL (top) and 24 h after the onset of differentiation (bottom). Peaks are colored according to their differential binding status. (**C**) Gene Ontology biological process enrichment analysis of H3K27me3 peaks gained (top) or lost (bottom) in *Jarid2* KO ESCs at 24 h after the onset of differentiation. (**D**) Genome browser tracks showing JARID2 and H3K27me3 signal at representative naive (*Klf4*) and formative (*Lef1*) genes in WT ESCs in 2iL and 24 h after the onset of differentiation, together with H3K27me3 signal in *Jarid2* KO cells. (**E**) Scatter plot comparing H3K27me3 signal in *Jarid2* KO versus WT ESCs, as determined by DiffBind. Peaks are colored according to quintiles of H3K27me3 signal defined across all peaks, with quintiles calculated independently for 2iL and 24 h after the onset of differentiation. (**F**) Scatter plot comparing H3K27me3 signal between 2iL and 24 h after the onset of differentiation in WT ESCs. Peaks are colored according to H3K27me3 quintiles, defined independently for each time point. (**G**) As in (F), with peaks colored according to whether they significantly gained or lost H3K27me3 during differentiation. (**H**) Bar plot showing the percentage of loci with significant changes in H3K27me3 during WT differentiation by H3K27me3 quintile. (**I**) Alluvial plot showing changes in H3K27me3 quintile assignment between 2iL and 24 h after the onset of differentiation in WT ESCs. (**J**) Violin plots showing gene expression log2 fold changes during differentiation for genes associated with regions bound by JARID2 and H3K27me3 or by H3K27me3 alone, in 2iL (left) and 24 h after the onset of differentiation (right), in *Jarid2* KO cells. Statistical significance is indicated as follows: ns, not significant (p ≥ 0.05); * p < 0.05; ** p < 0.01; *** p < 0.001; **** p < 0.0001. (**K**) As in (J), with genes stratified according to the H3K27me3 quintile of their associated regions. Statistical significance is indicated as follows: ns, not significant (p ≥ 0.05); * p < 0.05; ** p < 0.01; *** p < 0.001; **** p < 0.0001. (**L**) Violin plots showing H3K27me3 log2 fold changes during differentiation for regions associated with the gene signatures defined by (27). Statistical significance is indicated as follows: ns, not significant (p ≥ 0.05); * p < 0.05; ** p < 0.01; *** p < 0.001; **** p < 0.0001.

**Supplementary figure 5:**
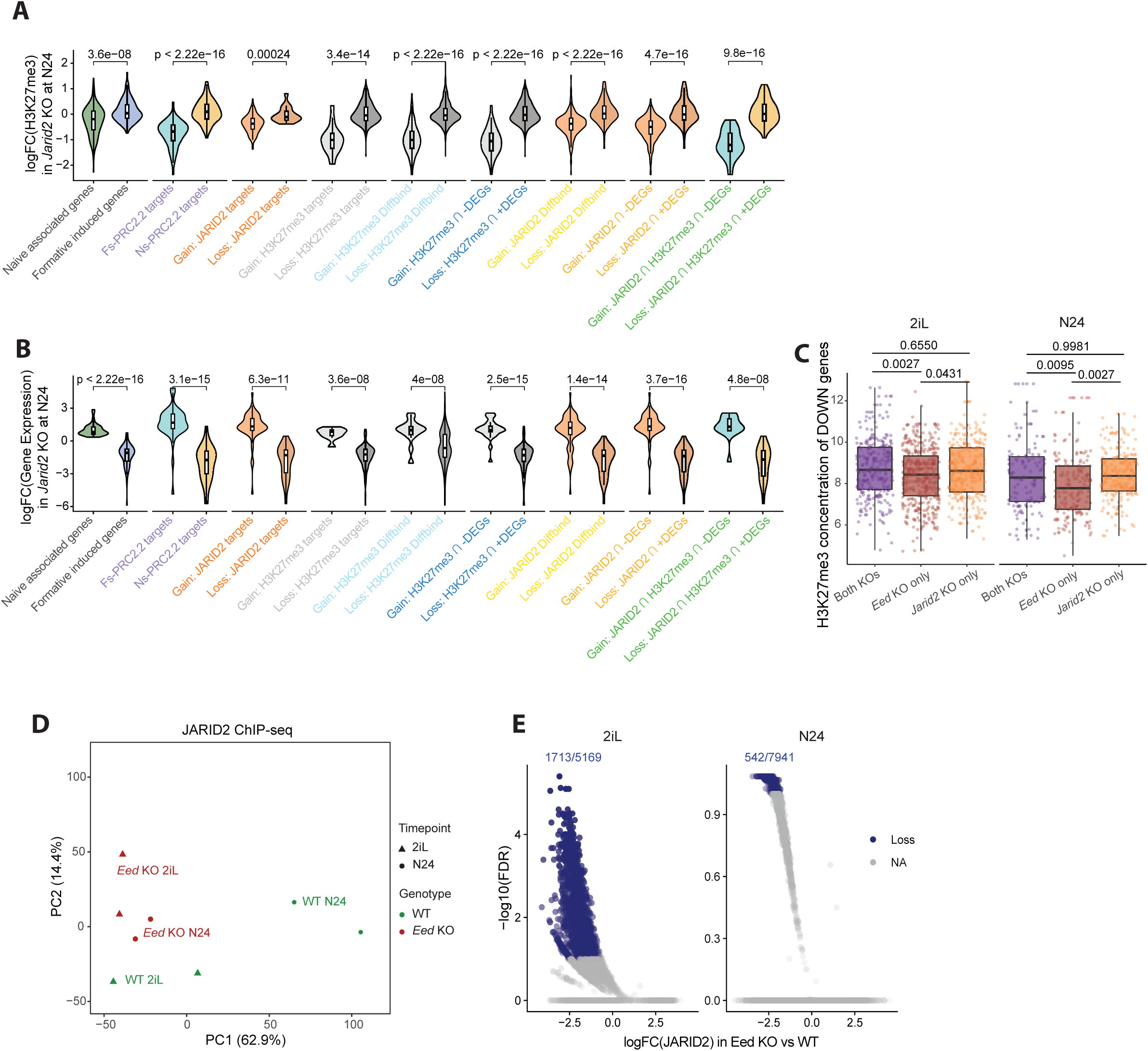
(**A**) Violin plots showing H3K27me3 log2 fold changes in *Jarid2* KO versus WT ESCs 24 h after the onset of differentiation for the gene groups defined in the Euler diagram in Figure 5D. The data were used to calculate the bootstrapped mean differences between gain- and loss-associated groups shown in Figure 5E. (**B**) As in (A), showing gene expression log2 fold changes. (**C**) Boxplots showing WT H3K27me3 levels, as determined by DiffBind, at loci associated with genes downregulated in *Jarid2* KO, *Eed* KO, or both, in 2iL and 24 h after the onset of differentiation. (**D**) PCA based on log2-normalized ChIP-seq read counts across differentially bound JARID2 peaks identified by DiffBind in WT differentiation and in *Eed* KO ESCs. (**E**) Volcano plots showing differential JARID2 binding in *Eed* KO versus WT ESCs in 2iL (left) and 24 h after the onset of differentiation (right).

**Supplementary Figure 6:**
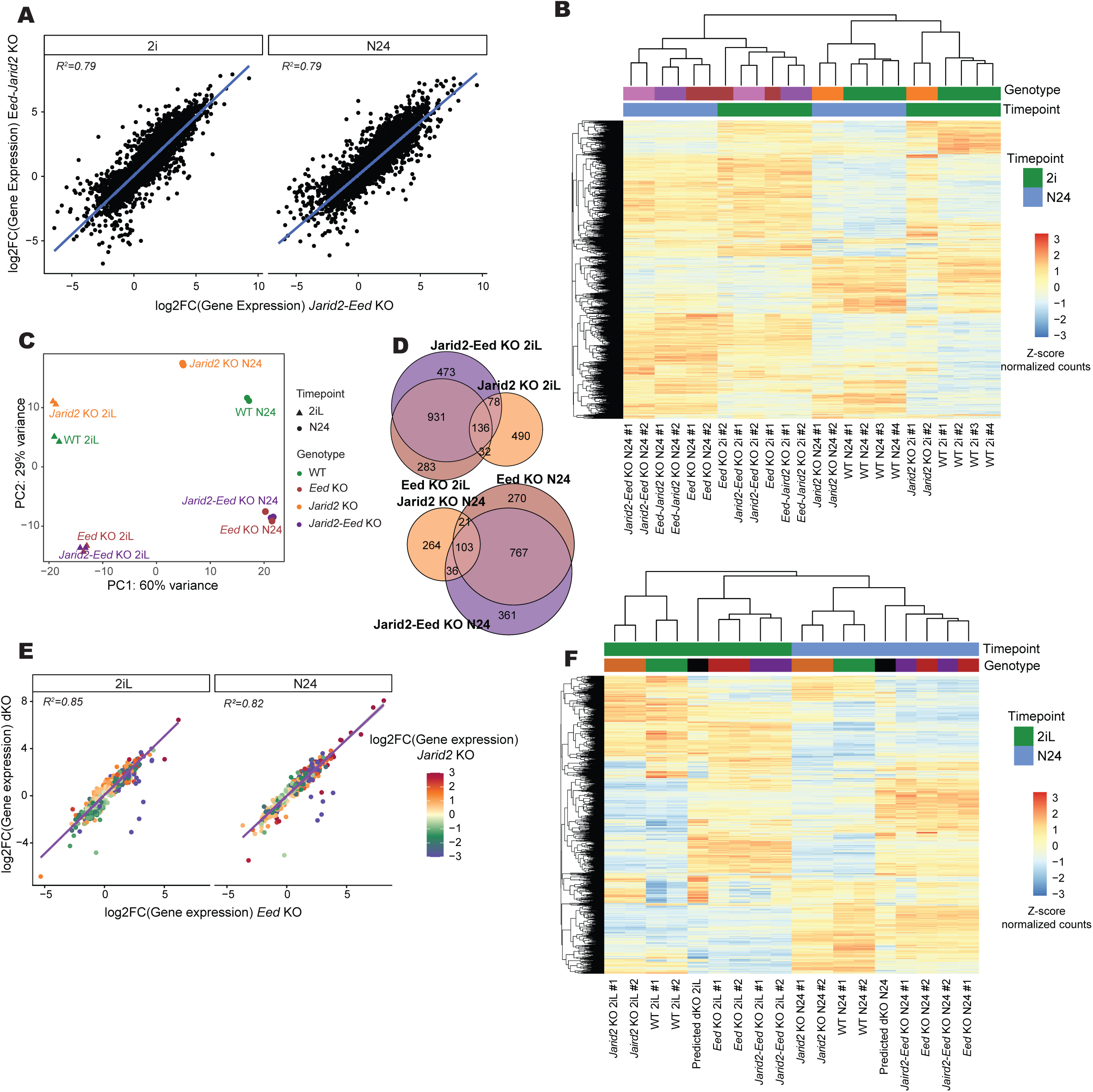
(**A**) Scatter plots comparing gene expression log2 fold changes in *Eed*–*Jarid2* KO versus *Jarid2*–*Eed* KO ESCs in 2i (left) and 24 h after the onset of differentiation (right). (R) indicates the Pearson correlation coefficient. (**B**) Heatmap showing genes differentially expressed during WT differentiation and in *Jarid2* KO, *Eed* KO, and the two reciprocal double-knockout lines relative to WT in 2i and 24 hours after the onset of differentiation. Genes and cell lines were hierarchically clustered. (**C**) PCA based on the 500 most variable genes represented in the heatmap in Figure 6D. (**D**) Euler diagrams showing the overlap of differentially expressed genes in 2iL (top) and 24 h after the onset of differentiation (bottom) across the indicated cell lines. (**E**) As in Figure 6E, restricted to genes differentially expressed in *Jarid2* KO ESCs. (R) indicates the Pearson correlation coefficient. (**F**) Heatmap showing genes differentially expressed during WT differentiation and in *Jarid2* KO, *Eed* KO, and double-KO ESCs relative to WT in 2iL and 24 hours after the onset of differentiation, including the predicted double-KO expression profile. Genes and samples were hierarchically clustered.

## REFERENCES

1. Leeb, M. and Wutz, A. (2012) Establishment of epigenetic patterns in development. Chromosoma, 121, 251–262.

2. Marks, H., Kalkan, T., Menafra, R., Denissov, S., Jones, K. and Hofemeister, H. (2012) The transcriptional and epigenomic foundations of ground state pluripotency. Cell., 149, 590 - 604.

3. Kalkan, T. and Smith, A. (2014) Mapping the route from naive pluripotency to lineage specification. Philosophical Transactions of the Royal Society of London B: Biological Sciences, 369.

4. Kalkan, T., Olova, N., Roode, M., Mulas, C., Lee, H.J., Nett, I., Marks, H., Walker, R., Stunnenberg, H.G., Lilley, K.S. et al. (2017) Tracking the embryonic stem cell transition from ground state pluripotency. Development, 144, 1221–1234.

5. Kim, H.J., Osteil, P., Humphrey, S.J., Cinghu, S., Oldfield, A.J., Patrick, E., Wilkie, E.E., Peng, G., Suo, S., Jothi, R. et al. (2020) Transcriptional network dynamics during the progression of pluripotency revealed by integrative statistical learning. Nucleic Acids Research, 48, 1828–1842.

6. Richard Albert, J., Urli, T., Monteagudo-Sánchez, A., Le Breton, A., Sultanova, A., David, A., Scarpa, M., Schulz, M. and Greenberg, M.V.C. (2025) DNA methylation shapes the Polycomb landscape during the exit from naive pluripotency. Nature structural & molecular biology, 32, 346–357.

7. Healy, E., Mucha, M., Glancy, E., Fitzpatrick, D.J., Conway, E., Neikes, H.K., Monger, C., Van Mierlo, G., Baltissen, M.P., Koseki, Y., et al. (2019) PRC2.1 and PRC2.2 Synergize to Coordinate H3K27 Trimethylation. Molecular Cell, 76, 437–452.e436.

8. Glancy, E., Wang, C., Tuck, E., Healy, E., Amato, S., Neikes, H.K., Mariani, A., Mucha, M., Vermeulen, M., Pasini, D. et al. (2023) PRC2.1- and PRC2.2-specific accessory proteins drive recruitment of different forms of canonical PRC1. Molecular Cell, 83, 1393–1411.e1397.

9. Loh, C.H., van Genesen, S., Perino, M., Bark, M.R. and Veenstra, G.J.C. (2021) Loss of PRC2 subunits primes lineage choice during exit of pluripotency. Nature Communications, 12, 6985.

10. Perino, M., van Mierlo, G., Loh, C., Wardle, S.M.T., Zijlmans, D.W., Marks, H. and Veenstra, G.J.C. (2020) Two Functional Axes of Feedback-Enforced PRC2 Recruitment in Mouse Embryonic Stem Cells. Stem cell reports, 15, 1287–1300.

11. Kumar, B., Navarro, C., Winblad, N., Schell, J.P., Zhao, C., Weltner, J., Baqué-Vidal, L., Salazar Mantero, A., Petropoulos, S., Lanner, F. et al. (2022) Polycomb repressive complex 2 shields naïve human pluripotent cells from trophectoderm differentiation. Nature cell biology, 24, 845–857.

12. Jiang, L., Huang, L. and Jiang, W. (2024) H3K27me3-mediated epigenetic regulation in pluripotency maintenance and lineage differentiation. Cell Insight, 3, 100180.

13. Zijlmans, D.W., Talon, I., Verhelst, S., Bendall, A., Van Nerum, K., Javali, A., Malcolm, A.A., van Knippenberg, S.S.F.A., Biggins, L., To, S.K., et al. (2022) Integrated multi-omics reveal polycomb repressive complex 2 restricts human trophoblast induction. Nature cell biology, 24, 858–871.

14. Marks, H., Kalkan, T., Menafra, R., Denissov, S., Jones, K., Hofemeister, H., Nichols, J., Kranz, A., Stewart, A.F., Smith, A. et al. (2012) The transcriptional and epigenomic foundations of ground state pluripotency. Cell, 149, 590–604.

15. Landeira, D., Sauer, S., Poot, R., Dvorkina, M., Mazzarella, L., Jørgensen, H.F., Pereira, C.F., Leleu, M., Piccolo, F.M., Spivakov, M. et al. (2010) Jarid2 is a PRC2 component in embryonic stem cells required for multi-lineage differentiation and recruitment of PRC1 and RNA Polymerase II to developmental regulators. Nature cell biology, 12, 618–624.

16. Pasini, D., Cloos, P.A., Walfridsson, J., Olsson, L., Bukowski, J.P., Johansen, J.V., Bak, M., Tommerup, N., Rappsilber, J. and Helin, K. (2010) JARID2 regulates binding of the Polycomb repressive complex 2 to target genes in ES cells. Nature, 464, 306–310.

17. Petracovici, A. and Bonasio, R. (2021) Distinct PRC2 subunits regulate maintenance and establishment of *Polycomb* repression during differentiation. Molecular Cell, 81, 2625-2639.e2625.

18. Lackner, A., Sehlke, R., Garmhausen, M., Giuseppe Stirparo, G., Huth, M., Titz-Teixeira, F., van der Lelij, P., Ramesmayer, J., Thomas, H.F., Ralser, M., et al. (2021) Cooperative genetic networks drive embryonic stem cell transition from naive to formative pluripotency. The EMBO journal, e105776.

19. Villegas, F., Lehalle, D., Mayer, D., Rittirsch, M., Stadler, M.B., Zinner, M., Olivieri, D., Vabres, P., Duplomb-Jego, L., De Bont, E., et al. (2019) Lysosomal Signaling Licenses Embryonic Stem Cell Differentiation via Inactivation of Tfe3. Cell Stem Cell, 24, 257–270 e258.

20. Li, M., Yu, J.S.L., Tilgner, K., Ong, S.H., Koike-Yusa, H. and Yusa, K. (2018) Genome-wide CRISPR-KO Screen Uncovers mTORC1-Mediated Gsk3 Regulation in Naive Pluripotency Maintenance and Dissolution. Cell reports, 24, 489–502.

21. Obier, N., Lin, Q., Cauchy, P., Hornich, V., Zenke, M., Becker, M. and Müller, A.M. (2015) Polycomb Protein EED is Required for Silencing of Pluripotency Genes upon ESC Differentiation. Stem Cell Reviews and Reports, 11, 50–61.

22. Pasini, D., Bracken, A.P., Hansen, J.B., Capillo, M. and Helin, K. (2007) The Polycomb Group Protein Suz12 Is Required for Embryonic Stem Cell Differentiation. Molecular and cellular biology, 27, 3769–3779.

23. Leeb, M., Pasini, D., Novatchkova, M., Jaritz, M., Helin, K. and Wutz, A. (2010) Polycomb complexes act redundantly to repress genomic repeats and genes. Genes & development, 24, 265–276.

24. Landeira, D., Bagci, H., Andrzej, Karen, Soza-Ried, J., Feytout, A., Webster, Z., Ndjetehe, E., Cantone, I., Helena et al. (2015) Jarid2 Coordinates Nanog Expression and PCP/Wnt Signaling Required for Efficient ESC Differentiation and Early Embryo Development. Cell reports, 12, 573–586.

25. Cerron-Alvan, L.M., Firfa, T., Pitasi, M., Löbker, A., Huth, M., Bindl, M., Drakos, L., Laos, T. and Leeb, M. (2026) Wt1 splice isoforms bias lineage programmes during formative pluripotency. Nature Communications.

26. Rossignoli, G., Oberhuemer, M., Brun, I.S., Zorzan, I., Osnato, A., Wenzel, A., van Genderen, E., Drusin, A., Panebianco, G., Magri, N., et al. (2025) Feeder-free culture of naive human pluripotent stem cells retaining embryonic, extraembryonic and blastoid generation potential. bioRxiv, 2025.2001.2017.633522.

27. Carbognin, E., Carlini, V., Panariello, F., Chieregato, M., Guerzoni, E., Benvegnu, D., Perrera, V., Malucelli, C., Cesana, M., Grimaldi, A. et al. (2023) Esrrb guides naive pluripotent cells through the formative transcriptional programme. Nature cell biology, 25, 643–657.

28. Santini, L., Kowald, S., Cerron-Alvan, L.M., Huth, M., Fabing, A.P., Sestini, G., Rivron, N. and Leeb, M. (2024) FoxO transcription factors actuate the formative pluripotency specific gene expression programme. Nat Commun, 15, 7879.

29. Smith, A. (2017) Formative pluripotency: the executive phase in a developmental continuum. Development, 144, 365–373.

30. Sanulli, S., Justin, N., Teissandier, A., Ancelin, K., Portoso, M., Caron, M., Michaud, A., Lombard, B., da Rocha, Simao T., Offer, J. et al. Jarid2 Methylation via the PRC2 Complex Regulates H3K27me3 Deposition during Cell Differentiation. Molecular Cell, 57, 769–783.

31. Li, G., Margueron, R., Ku, M., Chambon, P., Bernstein, B.E. and Reinberg, D. (2010) Jarid2 and PRC2, partners in regulating gene expression. Genes & development, 24, 368–380.

32. Leeb, M. and Wutz, A. (2010) Polycomb complexes - Genes make sense of host defense. Cell cycle, 9, 2692–2693.

33. Khoa, L.T.P., Yang, W., Shan, M., Zhang, L., Mao, F., Zhou, B., Li, Q., Malcore, R., Harris, C., Zhao, L. et al. (2024) Quiescence enables unrestricted cell fate in naive embryonic stem cells. Nature Communications, 15, 1721.

34. Zhou, C., Wang, M., Chen, Z. and Zhang, Y. (2026) Decoding stage-specific functions of PRC2 in early embryogenesis uncovers roles in preimplantation development and primordial germ cell fate. Nature cell biology, 28, 1700–1714.

35. Langmead, B. and Salzberg, S.L. (2012) Fast gapped-read alignment with Bowtie 2. Nature Methods, 9, 357–359.

36. Li, H., Handsaker, B., Wysoker, A., Fennell, T., Ruan, J., Homer, N., Marth, G., Abecasis, G., Durbin, R. and Subgroup, G.P.D.P. (2009) The Sequence Alignment/Map format and SAMtools. Bioinformatics, 25, 2078–2079.

37. Gaidatzis, D., Lerch, A., Hahne, F. and Stadler, M.B. (2015) QuasR: quantification and annotation of short reads in R. Bioinformatics, 31, 1130–1132.

38. Descostes, N., Tsirigos, A. and Reinberg, D. (2018) ChIPSeqSpike: A R/Bioconductor package for ChIP-Seq data scaling according to spike-in control. bioRxiv, 269118.

39. Jin, H., Kasper, L.H., Larson, J.D., Wu, G., Baker, S.J., Zhang, J. and Fan, Y. (2020) ChIPseqSpikeInFree: a ChIP-seq normalization approach to reveal global changes in histone modifications without spike-in. Bioinformatics, 36, 1270–1272.

40. Stovner, E.B. and Sætrom, P. (2019) epic2 efficiently finds diffuse domains in ChIP-seq data. Bioinformatics, 35, 4392–4393.

41. Krismer, K., Guo, Y. and Gifford, D.K. (2020) IDR2D identifies reproducible genomic interactions. Nucleic Acids Research, 48, e31–e31.

42. Yu, G., Wang, L.-G. and He, Q.-Y. (2015) ChIPseeker: an R/Bioconductor package for ChIP peak annotation, comparison and visualization. Bioinformatics, 31, 2382–2383.

43. Ramírez, F., Ryan, D.P., Grüning, B., Bhardwaj, V., Kilpert, F., Richter, A.S., Heyne, S., Dündar, F. and Manke, T. (2016) deepTools2: a next generation web server for deep-sequencing data analysis. Nucleic Acids Research, 44, W160–W165.

44. Zhu, L.J., Gazin, C., Lawson, N.D., Pagès, H., Lin, S.M., Lapointe, D.S. and Green, M.R. (2010) ChIPpeakAnno: a Bioconductor package to annotate ChIP-seq and ChIP-chip data. BMC Bioinformatics, 11, 237.

45. Lawrence, M., Huber, W., Pages, H., Aboyoun, P., Carlson, M., Gentleman, R., Morgan, M.T. and Carey, V.J. (2013) Software for computing and annotating genomic ranges. PLoS Comput Biol, 9, e1003118.

46. Klein, H.-U., Schäfer, M., Porse, B.T., Hasemann, M.S., Ickstadt, K. and Dugas, M. (2014) Integrative analysis of histone ChIP-seq and transcription data using Bayesian mixture models. Bioinformatics, 30, 1154–1162.

